# Mammary gland mechanosensory neurons required for oxytocin-dependent milk letdown

**DOI:** 10.64898/2026.12.07.771913

**Authors:** Briana G. Nixon, Isabella K. Succi, Vivian Babich, Sasha L. Fulton, Yu-Young Wesley Tsai, Anastasia M. Zavitsanou, Anna Zhukovskaya, Ishmail J. Abdus-Saboor

## Abstract

During lactation, mammalian mothers provide their offspring with milk, which is produced and secreted by the mammary gland. Suckling induces the milk ejection reflex, or milk letdown, characterized by hypothalamic activation that drives oxytocin secretion, mammary gland contraction, and milk release from the gland^1,2^. Although this neuroendocrine reflex was first described over 100 years ago^3^, the cellular and molecular details of how the suckling stimulus is detected remain unknown. Here, we define sensory neuron innervation of the lactating mammary gland and uncover regional organization, with CGRP^+^Smr2^+^ high-threshold mechanoreceptors (HTMRs) densely innervating the nipple, and TrkB^+^ low-threshold mechanoreceptors (LTMRs) densely innervating the lactiferous ducts in close association with S100b^+^ glia. We performed single-nucleus RNAseq and ATACseq across states of lactation, which revealed a dynamic cellular architecture of the mammary gland and uncovered a neuron-interacting gene program enriched in fibroblasts and myoepithelial cells. Focusing on LTMRs in the mammary gland, we observed that deletion of TrkB in peripheral sensory neurons depletes duct-innervating mechanosensors and produces a substantial defect in lactation: litters gain 50% less mass over the first week of life, circulating oxytocin is reduced, and milk builds up in the mother’s mammary gland despite pup suckling. Mammary glands from these mice develop normally, maintain their requisite cell types, produce milk, and contract in response to oxytocin, suggesting that the defect resides in the milk ejection reflex and not in the local tissue. Confirming this prediction, in TrkB conditional knockout mice, fiber photometry recordings of oxytocin neurons in the hypothalamus of nursing dams revealed greatly reduced bursts of activity during pup suckling. Altogether, these findings define the mammary gland as a vital sensory organ, establish the lactiferous duct as a site of mechanosensation, and establish TrkB^+^ touch neurons as an essential afferent arm of the body-brain-body reflex that is critical for milk release during lactation.

## INTRODUCTION

Lactation is essential to mammalian survival, and it occurs during a critical developmental window when offspring are incapable of meeting their own bodily needs. Breast milk provides offspring with nourishment as well as immune mediators, enzymes, microbiota, and hormones that are essential for thriving in early life^4–6^. Therefore, a dedicated neuroendocrine reflex known as the milk ejection reflex, or milk letdown, has evolved to ensure that milk is transferred efficiently from mother to offspring. As part of this reflex, peripheral detection of the suckling stimulus drives pulsatile activity of oxytocinergic neurons in the paraventricular nucleus of the hypothalamus (PVH)^7,8^, which promotes maternal behaviors^9^ and triggers oxytocin secretion into the bloodstream from the posterior pituitary gland^10,11^. Moving from brain to body, circulating oxytocin acts on receptors on myoepithelial cells that surround milk-producing alveoli, causing their contraction and forcing milk through the ductal network, out of the mother’s gland, and into the mouth of the suckling offspring^10^. A parallel pathway, driven by prolactin, is required for milk production in the gland during lactation, which is also produced downstream of the suckling stimulus^12,13^.

The central role of the milk ejection reflex in lactation was originally described in 1910^3^, and yet the initiating mechanosensory neurons of the mammary gland that detect nursing offspring remain undefined. The adult mammary gland in humans and rats is known to be innervated by neurons^14^. Classical studies described nerve fibers associated with the nipple and loosely wrapped around the lactiferous ducts^14–16^, but the molecular identity of these neurons, the compartments they innervate, and their functional contribution to lactation have not been established. While heterogeneous cutaneous somatosensory innervation has been well-described in glabrous and hairy skin^17–19^, whether a comparable organization exists in the mammary gland, an exocrine organ that plays a key role within the mammalian mother-infant dyad^20^, is unknown.

Here, we use a combination of mouse genetics, single-nucleus multiome sequencing, behavioral paradigms, *ex-vivo* mammary gland contraction assays, neuroanatomical mapping, and *in vivo* brain imaging to elucidate sensory neuron innervation of the mammary gland and define its contributions to lactation. We find that neuronal innervation is regionally specialized, with distinct molecularly-defined populations enriched in the nipple versus lactiferous ducts. Importantly, we identify a requirement for TrkB-dependent mechanosensors in the duct for oxytocin release and the milk ejection reflex during lactation.

## RESULTS

### The mammary gland undergoes broad changes in cell composition, gene expression, and chromatin accessibility across physiological states, which impact neuron-interacting genes

The mammary gland is highly dynamic, undergoing cycles of growth, lactation, and involution during successive reproductive cycles. To survey this changing landscape, we performed single-nucleus multiome sequencing on glands from nulliparous, pregnant, lactating, and involuting C57Bl/6 females (Extended Data Fig. 1a-b). We identified 16 cell types, including multiple lactocyte subsets, myoepithelial cells, macrophages, lymphocytes, adipocytes, and endothelial cells (Fig. 1a, Extended Data Fig. 1c-d), in broad agreement with published datasets^21–23^. Focusing on nulliparous, pregnant, and lactating states for subsequent analyses, relative abundance of genes and cell types shifted with physiological state, with three distinct milk-producing lactocyte cell types enriched in pregnant and lactating samples and adipocytes in nulliparous samples, while endothelial cells were comparably represented throughout (Fig. 1b, Extended Data Fig. 1e), highlighting the cell populations that differentiate and expand in response to changing physiological states.

**Figure 1.**
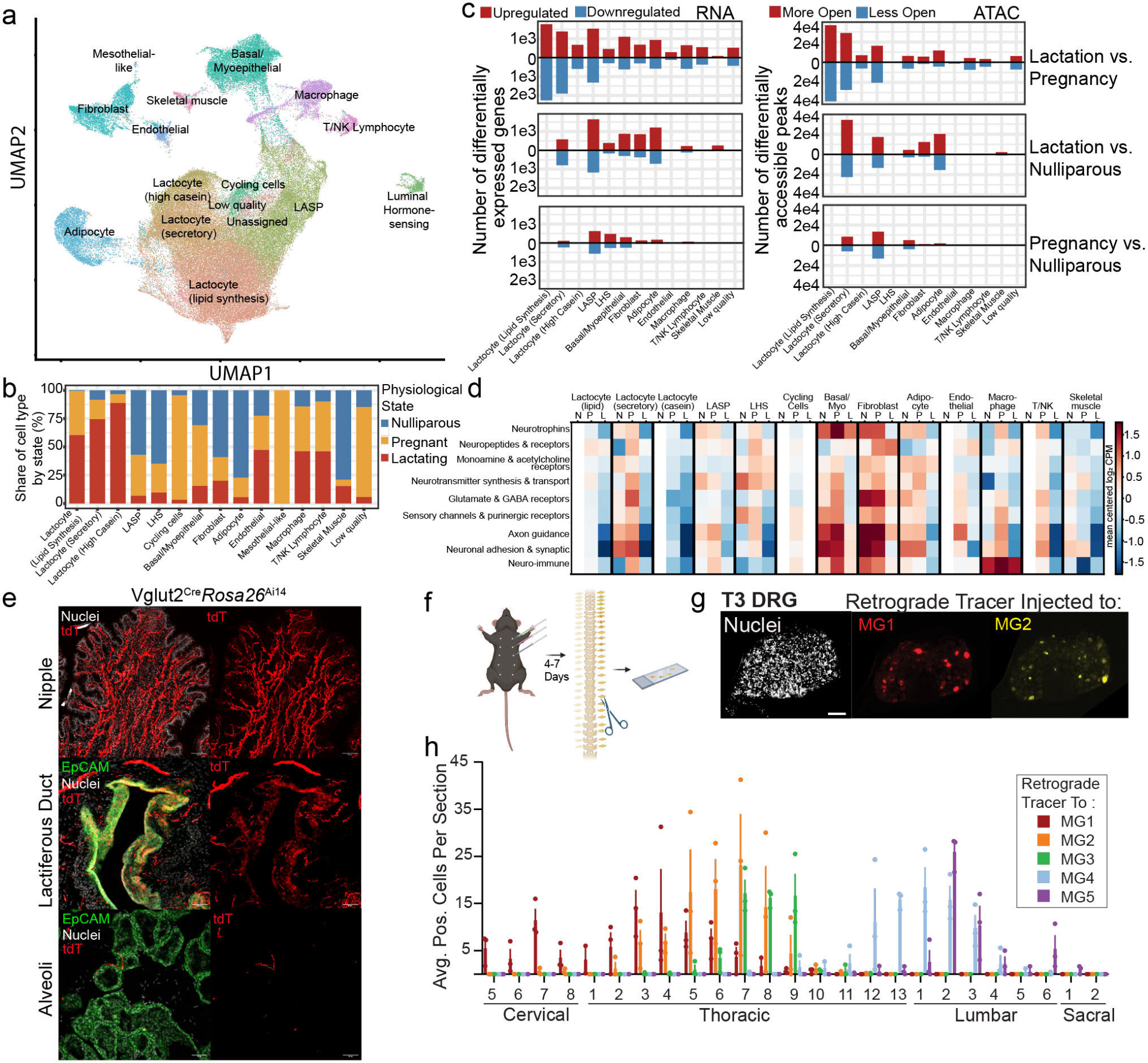
| Single-nucleus multiome of the mammary gland reveals state-dependent changes in neuron-interacting gene programs and region-specific DRG innervation. (a) UMAP of 16 cell-type clusters from single nuclei of nulliparous, pregnant, lactating, and involuting C57Bl/6 mammary glands. (b) Proportion of nuclei in each cluster derived from nulliparous (blue), pregnant (yellow), and lactating (red) states. (c) Differentially expressed genes (left) and differentially accessible peaks (right) from pseudobulk comparisons of lactation versus pregnancy (top), lactation versus nulliparous (middle), and pregnancy versus nulliparous (bottom); only clusters with significant differences are shown. (d) Expression changes in neuron-interacting gene sets across states by cell type; name of gene set indicated at left. Red, upregulated; blue, downregulated. Number of genes per group: neurotrophins (n=20), neuropeptides & receptors (n=16), monoamine & acetylcholine receptors (n=18), neurotransmitter synthesis & transport (n=6), glutamate & GABA receptors (n=22), sensory channels & purinergic receptors (n=11), axon guidance (n=50), neuronal adhesion & synaptic (n=24), neuro-immune (n=4). (e) Sensory innervation of the lactating gland in Vglut2^tdT^ mice at the nipple (top), lactiferous duct (middle), and alveoli (bottom). Merge with nuclei (Hoechst, gray) and epithelium (EpCAM, green) at left; tdT (red) at right. (f) Schematic of intraductal retrograde tracing. Wheat germ agglutinin conjugated to one of three fluorophores was injected into each of three mammary glands per lactating mouse. Four to seven days later, DRGs were harvested, sectioned, imaged, and labeled cell bodies quantified. (g) Third thoracic DRG from a mouse injected in the 1st and 2nd mammary glands, showing tracer-specific labeling. (h) Labeled cells per DRG section by injected gland. Images are maximum projections; scale bar, 100 μm. Data are mean ± SEM. In h, each point is one mouse, averaged across ≥5 sections per DRG; *n* = 3 mice per gland per DRG.

Gene expression and chromatin accessibility changed substantially within cell types across conditions, most markedly in the three milk-producing lactocyte cell types and luminal adaptive secretory precursor (LASP) cells, supporting the rapidly changing epithelial populations^21,24,25^, and least in endothelial and immune populations (Fig. 1c), highlighting how some cell types are more responsive to the changing physiological states, while others maintain a more fixed identity.

Both sensory and sympathetic innervation of the mammary gland has been observed^14,26–28^, and sensory input from the gland is required for the milk ejection reflex, yet the gland changes dramatically with each reproductive cycle. We therefore asked which cell types might support innervation of this changing tissue, examining gene sets related to axon guidance, neurotrophic factors, and neuronal adhesion (Fig. 1d, Extended Data Fig. 1f). Many of these genes were upregulated during pregnancy across multiple cell types, coinciding with the period of most dramatic organ growth, when innervation would need to expand alongside the tissue (Fig. 1d). Basal/myoepithelial cells and fibroblasts showed the highest and most sustained expression (Fig. 1d, Extended Data Fig. 1f), identifying these cell types as candidate sources of trophic and guidance signals for neurons in the gland.

### The lactating mammary gland is densely innervated by neurons at the nipple and lactiferous ducts

Despite the established role of neuronal innervation in the milk ejection reflex, the sensory innervation of this organ is poorly characterized. To survey the innervation landscape, we imaged tdTomato (tdT)⁺ projections of a broad class of excitatory glutamatergic neurons in lactating *Slc17a6*^Cre^*Rosa26*^LSL-tdTomato^ (Vglut2^tdT^) mice, which express tdT in sensory but not sympathetic neurons. Neuronal innervation was dense in the nipple and lactiferous ducts and sparse in the alveoli (Fig. 1e).

To confirm a dorsal root ganglion (DRG) origin of this sensory innervation and to generate a comprehensive map of which DRGs supply each of the five gland pairs, we performed intraductal injections of distinct fluorescently-labeled retrograde tracers into staggered glands per mouse and quantified labeled cell bodies in each DRG along the spinal column (Fig. 1f-h, Extended Data Fig. 2a-b). Each gland was innervated by multiple DRGs, and each DRG innervated multiple glands, as previously observed in rats^29^(Fig. 1g-h, Extended Data Fig. 2b). The gland therefore receives robust, regionally distributed DRG innervation.

### Smr2^+^ high-threshold mechanoreceptors densely innervate the nipple

Given the molecular heterogeneity of DRG neurons^30^, we surveyed which subsets innervate each region, beginning with the nipple as the presumptive site of suckling detection. CGRP was expressed in a subset of glutamatergic nipple-innervating neurons (Fig. 2a), consistent with descriptions in rats and humans^14,16^. CGRP is expressed by multiple DRG cell types, including small-diameter peptidergic c-fibers and medium-diameter Aδ high threshold mechanoreceptors (Aδ-HTMRs)^30^. In other glabrous skin, CGRP^+^ medium- and large-diameter neurons are exclusively Aδ-HTMRs^31^. To test whether this held true in the nipple, we examined tissue from *Smr2*^Cre^*Rosa26*^LSL-tdT^ (Smr2^tdT^) mice, which have tdTomato expression specifically in Aδ-HTMRs^31^. Indeed, nearly all CGRP⁺ nipple projections were tdT⁺ (Fig. 2b). These neurons are activated only by high, potentially damaging forces^31^, suggesting they may play a protective role and be more likely to detect injury as opposed to the suckling stimulus itself, although this remains to be tested.

**Figure 2.**
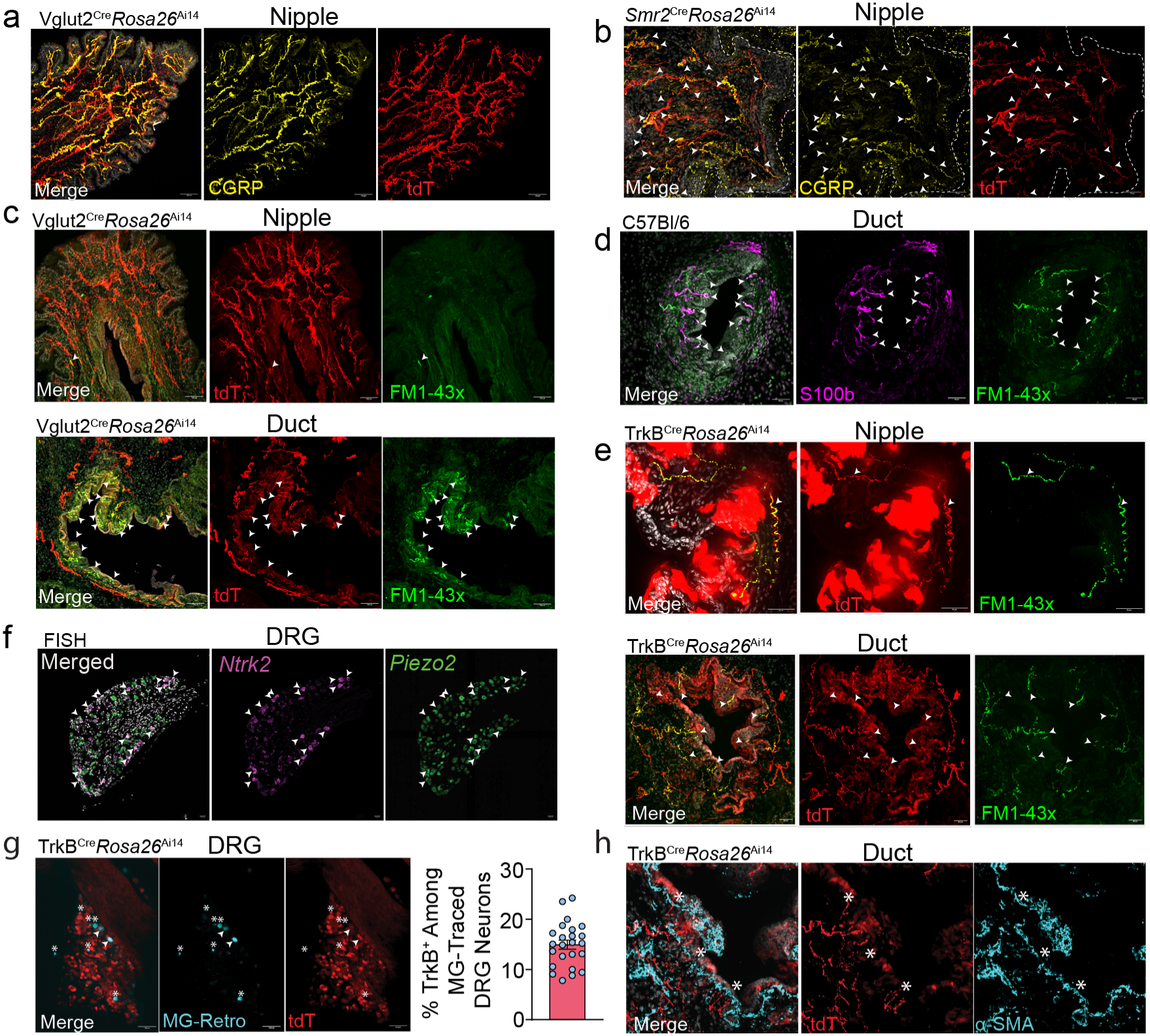
| The nipple is innervated by CGRP^+^Smr2^+^ Aδ-HTMRs, while lactiferous ducts are innervated by TrkB^+^ LTMRs associated with S100b^+^ glia. **(a,b)** CGRP immunostaining in the nipple of lactating Vglut2^tdT^ **(a)** and Smr2 ^tdT^ **(b)** mice. Merge with nuclei (Hoechst, gray) at left; CGRP (yellow) center; tdT (red) right. Arrowheads, CGRP⁺tdT⁺ projections. **(c)** FM1-43x labeling in the nipple (upper) and lactiferous duct (lower) of a lactating Vglut2 ^tdT^ mouse. Merge (left), tdT (red, center), FM1-43x (green, right). Arrowhead, FM1-43x⁺tdT⁺ projection. **(d)** S100b immunostaining in the lactiferous duct of a lactating C57Bl/6 mouse. Merge (left), S100b (purple, center), FM1-43x (green, right). Arrowheads, S100b⁺FM1-43x⁺ projections. **(e)** FM1-43x labeling in the nipple (upper) and lactiferous duct (lower) of a lactating TrkB^tdT^ mouse. Merge (left), tdT (red, center), FM1-43x (green, right). Arrowhead, FM1-43x⁺tdT⁺ projection. **(f)** Fluorescence in situ hybridization for *Piezo2* and *Ntrk2* in DRG from a lactating control mouse. Merge with DAPI (gray, left), *Ntrk2* (magenta, center), *Piezo2* (green, right). Arrowheads, *Ntrk2*⁺*Piezo2*⁺ neurons. **(g)** Colocalization of retrograde tracer and tdT in RIMS-cleared lumbar DRGs from lactating TrkB^tdT^ mice, 4–7 days after intraductal injection into the 4th and 5th mammary glands. Merge (left), WGA-647 (cyan, center), tdT (red, right). The percentage of tracer⁺ neurons co-expressing tdT is quantified at right. **(h)** α-SMA immunostaining in the lactiferous duct of a lactating TrkB ^tdT^ mouse. Merge (left), tdT (red, center), α-SMA (green, right). Asterisks, tdT⁺ projections adjacent to α-SMA⁺ cells. Images are maximum projections except (g), which is single z-plane; scale bar, 100 μm. Data are mean ± SEM. Each point in (g) is one lumbar DRG (2-7 DRGs per mouse, n=5 mice).

### TrkB^+^ low-threshold mechanoreceptors densely innervate the lactiferous ducts

Examining other mechanosensory subsets, we next asked whether low-threshold mechanoreceptors (LTMRs) innervate the gland, using the dye FM1-43x to label Piezo2-expressing mechanoreceptors^32^. FM1-43x labeling in lactating Vglut2^tdT^ mouse mammary glands was robust in the lactiferous ducts and nearly absent from the densely innervated nipple (Fig. 2c). FM1-43x⁺ neurites were also closely associated with S100b⁺ glia, particularly at the luminal interface of the duct (Fig. 2d). Consistent with its Piezo2 specificity, FM1-43x labeled few Smr2⁺ DRG neurons (Extended Data Fig. 3b), as Aδ-HTMRs do not express high levels of Piezo2^31^. However, FM1-43x labeling occurred both in the presence and absence of pups during dye incubation and across reproductive states (Extended Data Fig. 3a and data not shown), indicating that FM1-43x may label this subset of mechanoreceptors at baseline. Even so, the distribution of FM1-43x labeling implicated the duct as a principal site of mechanosensory innervation in the mammary gland.

We predicted that these sensory neurons in the lactiferous ducts express TrkB, which is encoded by the gene *Ntrk2*. Prior work demonstrated that sensory neurons innervating the developing mammary ducts express TrkB and rely on sexually dimorphic expression of BDNF in the developing gland in female mice ^33^. Moreover, in the periphery, TrkB is largely restricted to Aδ-LTMRs and a subset of Aβ-LTMRs, which express Piezo2^30,34^. Indeed, using a TrkB reporter mouse line (*Ntrk2*^Cre^*Rosa26*^Ai^^14^ [TrkB^tdT^]), we observed that tdT⁺ neurites were abundant in the duct, sparse in the nipple, and co-labeled by FM1-43x (Fig. 2e). *Piezo2* and *Ntrk2* transcripts colocalized in DRGs from lactating mice (Fig. 2f) and most FM1-43x⁺ DRG cell bodies were tdT⁺ (Extended Data Fig. 3c). Additionally, retrograde tracing showed that TrkB⁺ neurons comprised ∼15% of lumbar DRG neurons innervating the 4th and 5th mammary glands (Fig. 2g). This confirms that there are MG-innervating DRG sensory neurons that express TrkB, and that these are distinct from any TrkB-expressing sympathetic neurons that may be present in the gland^28^.

Intriguingly, our single-nucleus multiome data suggested a cellular source for this innervation. Myoepithelial cells, which form the basal layer of both the lactiferous ducts and alveoli, highly expressed *Bdnf,* the high-affinity TrkB ligand, across nulliparous, pregnant, and lactating states (Extended Data Fig. 1f). These cells also expressed *Ntf3*, which signals through TrkC, a receptor expressed by some Aβ mechanosensors, and which was sharply upregulated during pregnancy and sustained through lactation (Extended Data Fig. 1f). Consistent with a direct interaction, α-SMA⁺ ductal myoepithelium was immediately adjacent to TrkB⁺ projections (Fig. 2h). The lactiferous duct is therefore densely innervated by TrkB^+^ mechanosensors, and its myoepithelium expresses both *Bdnf* and genes involved in axon guidance and neuronal adhesion (Fig. 1d). This configuration is well-suited to establishing and maintaining mechanosensory innervation of this compartment during lactation.

### TrkB-dependent peripheral neurons are required for proper lactation

To determine whether TrkB^+^ touch neurons are important for lactation, we deleted *Ntrk2* in peripheral neurons. We first assessed the fidelity of our conditional genetic knockout and confirmed that *Avil*^Cre^*Ntrk2*^F/N^ (*Avil*^ΔNtrk2^) mice lack expression of *Ntrk2* in dorsal root ganglia, while expression of *Ntrk2* was unperturbed in the brain (Fig. 3a, Extended Data Fig. 4a)^33^. Although *Avil*^ΔNtrk2^ mice lack Krause corpuscles of the female genitalia ^35^, they successfully became pregnant, gave birth, and reared litters. In lactating glands, FM1-43x^+^ ductal projections were lost entirely, while rare FM1-43x^+^ nipple projections were unchanged relative to littermate *Ntrk2*^F/N^ dams (Fig 3b). We also observed a loss in duct-associated S100b^+^ cells (Fig 3c), supporting the idea that TrkB^+^ ductal-innervating neurons and their associated glia are depleted in these mice, as has been described for TrkB^+^ neuron-associated S100b^+^ Meissner and Krause corpuscles^35,36^.

**Figure 3.**
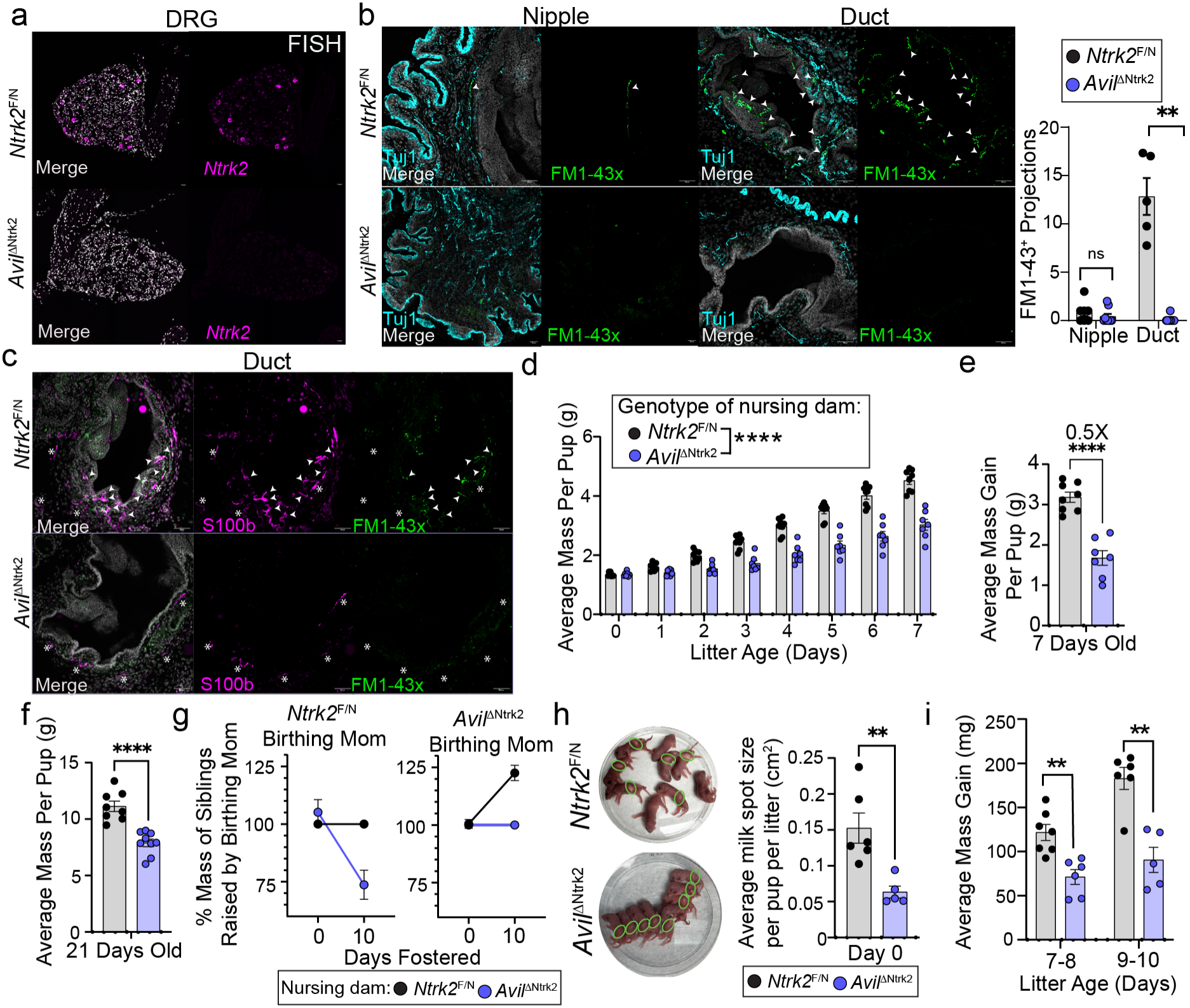
| *Avil*^ΔNtrk2^ dams have a substantial lactation defect. **(a)** Fluorescence in situ hybridization for *Ntrk2* (magenta) with DAPI (gray) in DRG from lactating *Ntrk2*^F/N^ and *Avil*^ΔNtrk2^ mice. **(b)** FM1-43x⁺ projections in the nipple (left) and lactiferous duct (right) of lactating *Ntrk2*^F/N^ and *Avil*^ΔNtrk2^ mice. FM1-43x (green) shown alone and merged with βIII-tubulin (cyan) and Hoechst (gray); quantification at right. Arrowhead, FM1-43x⁺ projection. Mice received FM1-43x intraperitoneally 20 h before harvest and remained with their litters. **(c)** S100b immunostaining in the lactiferous duct of lactating *Ntrk2*^F/N^ (top) and *Avil*^ΔNtrk2^ (bottom) mice. Merge with Hoechst (gray, left), S100b (magenta, center), FM1-43x (green, right). Arrowheads, S100b⁺FM1-43x⁺ projections; asterisks, S100b⁺FM1-43x⁻ staining. **(d)** Daily pup mass gain over the first seven days of life in litters reared by *Ntrk2*^F/N^ (black) and *Avil*^ΔNtrk2^ (purple) dams. **(e)** Mass change from birth to postnatal day 7. **(f)** Pup mass at weaning (postnatal day 21). **(g)** Mass of cross-fostered pups relative to siblings remaining with the birth dam, at days 0 and 10 of fostering; mean of three fostered litters. **(h)** Milk spot size in newborn pups (green circle, representative image at left); quantification at right. **(i)** Milk acquisition assay: pups were separated from the dam for 2 h and reunited for 1 h, with mass recorded before and after the 1 h. Mean mass gain per pup is shown, with sessions held on postnatal days 7 and 8 pooled, and 9 and 10 pooled, no litters had more than 1 session in each two-day window. Images are maximum projections; scale bar, 100 μm. Data are mean ± SEM. In **b**, each point is one mouse, averaged across ≥5 fields of view per region. In **d–f, h** each point is one litter from first-time mother, showing the per-pup average across the litter. **i**: each point is the litter average for one session for the litter of one dam. Statistics: unpaired Welch’s *t*-test (**b, e, f, h, i**); two-way ANOVA (**d**). \*\**P* < 0.01; \*\*\*\**P* < 0.0001.

Interestingly, genetic ablation of TrkB^+^ touch neurons led to profound lactation defects. Pups were born at equal mass but gained less daily mass when reared by *Avil*^ΔNtrk2^ dams, in both first and subsequent litters (Fig. 3d, Extended Data Fig. 4b), amounting to a 50% smaller increase from birth to day 7 (Fig. 3e). The difference persisted to weaning (Fig. 3f) and was not explained by litter size (Extended Data Fig. 4c-d). Cross-fostering established that the phenotype tracked with the lactating caregiver rather than the birthing mother: pups born to *Avil*^ΔNtrk2^ dams gained more mass when fostered by controls, and the reciprocal was also true (Fig. 3g). Litters reared by *Avil*^ΔNtrk2^ dams had smaller milk spots as newborns (Fig. 3h) and acquired less milk during a controlled one-hour nursing session in their second week of life (Fig. 3i).

### Mammary glands from *Avil*^ΔNtrk2^ mice develop and function normally

Because TrkB^+^ touch neurons are presumably absent from embryonic stages^33^, and innervation has been proposed to influence gland development^27^, we asked whether the lactational defect reflected altered gland biology. Hematoxylin and eosin staining revealed no gross structural differences across nulliparous, pregnant, and lactating states (Extended Data Fig. 5). Single-nucleus multiome sequencing of nulliparous and lactating glands from both genotypes likewise showed few differences (Fig. 4a, Extended Data Fig. 6a). Nulliparous glands had no significantly differentially accessible peaks and few differentially expressed genes, mostly in adipocytes and related to metabolism, and lactating glands showed differential expression only in lactocytes, involving lipid biosynthesis and translation-related pathways (Fig. 4b, Extended Data Fig. 6b-d). Lactation-induced immune populations were also unaffected, with equal numbers of lactation-associated macrophages and mammary intraepithelial lymphocytes per gram of tissue (Fig. 4c)^37–40^.

**Figure 4.**
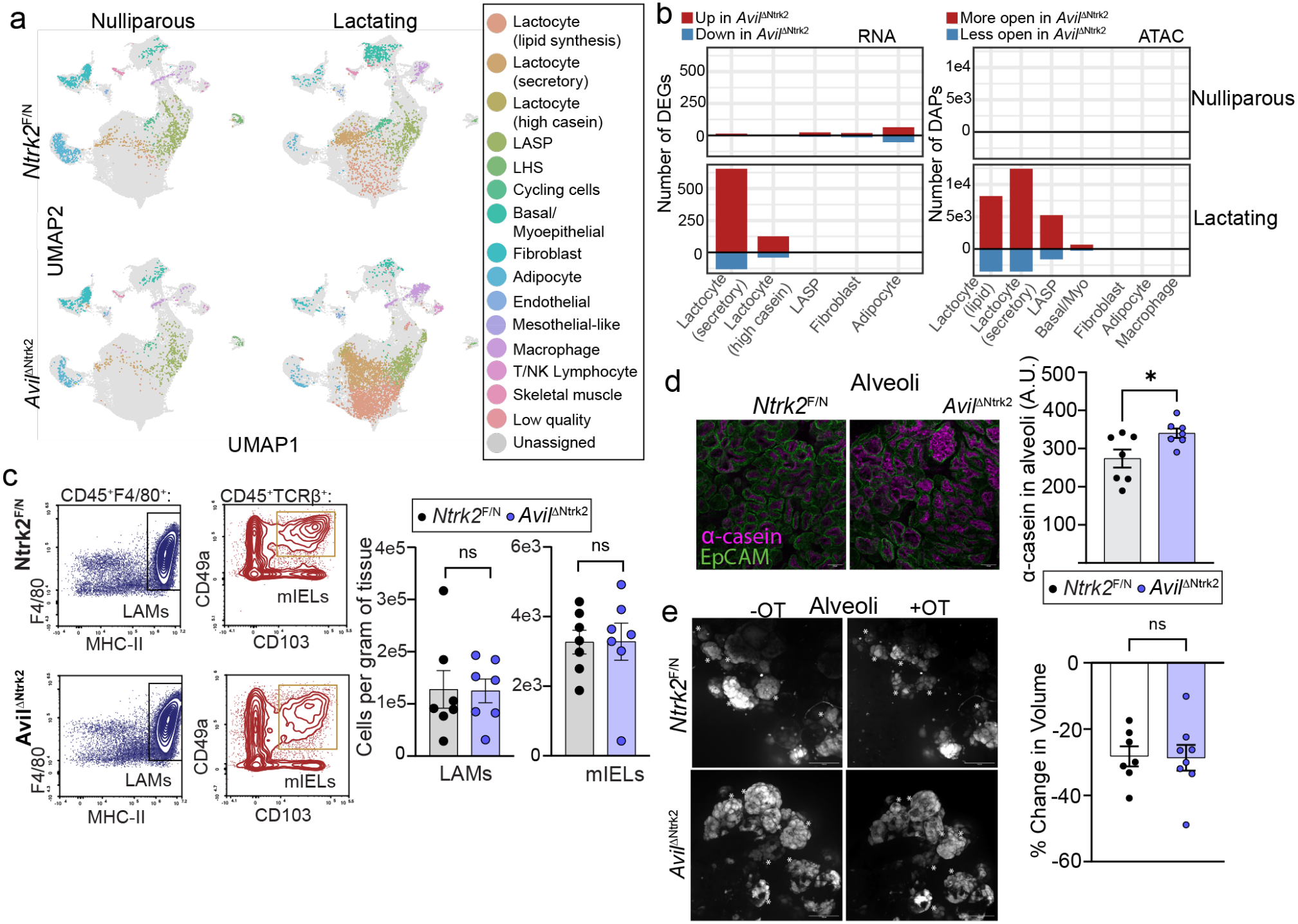
| Mammary glands from *Avil*^ΔNtrk2^ mice develop and function normally, but display milk accumulation in the gland during nursing. (a) Single nuclei from nulliparous and lactating mammary glands of *Ntrk2*^F/N^ and *Avil*^ΔNtrk2^ mice, projected onto the UMAP from Fig. 1a. **(b)** Differentially expressed genes (left) and differentially accessible peaks (right) between genotypes in nulliparous (top) and lactating (bottom) glands; only cell types with significant differences are shown. **(c)** Lactation-associated macrophages (LAMs) and mammary intraepithelial lymphocytes (mIELs) in lactating glands of *Ntrk2*^F/N^ (top) and *Avil*^ΔNtrk2^ (bottom) mice. Representative plots at left, quantification per gram of tissue at right. **(d)** α-casein within alveoli, delineated by EpCAM (green). Representative images at left, quantification at right. (e) *Ex vivo* mammary gland contraction in response to oxytocin. Freshly harvested lactating gland was labeled with CellTracker and imaged for 6 min, with oxytocin added after the start of the recording. Representative stills at left, quantification at right. Asterisks, alveoli traced for volume change. Images are maximum projections; scale bar, 100 μm. Data are mean ± SEM. In **c**, each point is one gland (1–2 glands per mouse; *n* = 4 mice per genotype). In **d**, each point is one mouse, averaged across 20 alveoli per image and 5 images per mouse. In **e**, each point is one gland, averaged across 7 alveoli per field, 2 recordings per gland, 1–3 glands per mouse; *n* = 5 *Ntrk2*^F/N^ and 4 *Avil*^ΔNtrk2^ mice. Statistics: unpaired Welch’s *t*-test (**c–e**). \**P* < 0.05.

Milk production was also intact. Unexpectedly, *Avil*^ΔNtrk2^ glands showed increased α-casein within alveolar lumens (Fig. 4d). This striking phenotype is consistent with accumulated milk in the dam’s mammary gland, despite pup suckling. The high number of differentially expressed genes and differentially accessible peaks in the milk-producing lactocytes in *Avil*^ΔNtrk2^ dams (Fig. 4b), might be a consequence, or compensatory gene expression program due to feedback from milk accumulation in the gland. To test whether myoepithelial cells were still competent to respond to oxytocin, we performed *ex vivo* alveolar contraction assays and found no difference between genotypes (Fig. 4e). The *Avil*^ΔNtrk2^ gland therefore develops normally, produces milk, and remains competent to contract in response to oxytocin.

### *Avil*^ΔNtrk2^ mice do not display defects in pup-directed maternal behavior

To ask whether reduced pup growth reflected impaired maternal care, we separated dams from pups for one hour and returned the pups scattered outside the nest, scoring latency to first pickup, average retrieval time per pup, and subsequent time on nest. *Avil*^ΔNtrk2^ dams showed no difference in latency and in fact retrieved pups faster than controls, in both first and repeat trials with litters matched for age and size (Fig. 5a-b, Extended Data Fig. 7a-c). Pup vocalizations are a potent trigger of maternal retrieval, and more vocal pups are retrieved more quickly^9,41,42^, so it is possible that differences in pup calling contribute to this effect.

**Figure 5.**
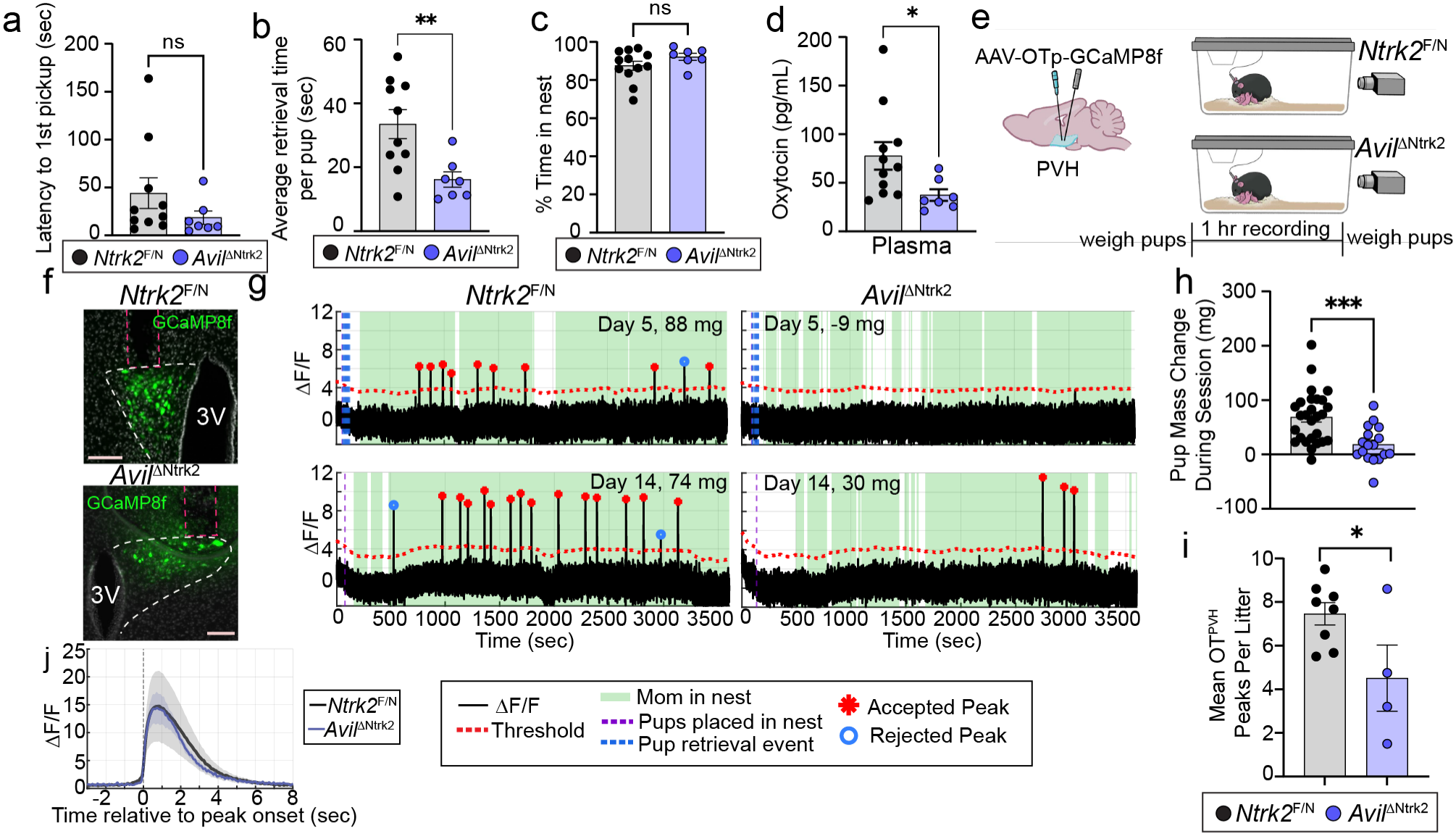
| Loss of peripheral TrkB^+^ neurons does not disrupt maternal behavior but reduces circulating oxytocin and OT^PVH^ neuron activity during nursing. (a–c) First pup retrieval trial in primiparous *Ntrk2*^F/N^ (black) and *Avil*^ΔNtrk2^ (purple) dams, showing latency to first pup pickup **(a)**, mean retrieval time per pup **(b)**, and percent time on nest during the 1 h observation following the trial **(c)**. **(d)** Plasma oxytocin in lactating dams, measured by Luminex xMAP. **(e)** Schematic of fiber photometry experiments. **(f)** Fiber placement and GCaMP expression in the PVH. **(g)** Representative ΔF/F traces with behavioral annotations and pup mass change, shown for two sessions per genotype at early (postnatal day 5) and later (day 14) stages of lactation. Red dotted line, detection threshold; red asterisks, confirmed peaks; blue circles, rejected peaks. **(h, i)** Pup mass change **(h)** and mean number of OT^PVH^ peaks across sessions per litter **(i). (j)** Peri-peak average of all confirmed peaks across all sessions, split by genotype. Images are maximum projections; scale bar, 100 μm. Data are mean ± SEM. In a–d, each point is one mouse. In h, each point is from one session; in i, each point is one litter (mean across its sessions); n = *Ntrk2*^F/N^: 8 litters, 5 mice; *Avil*^ΔNtrk2^: 4 litters, 2 mice. Statistics: unpaired Welch’s *t*-test **(a–d, h)**; Linear mixed-effects model with genotype and postpartum day as fixed effects and a random intercept for litter: β = -3.07 peaks per session, 95% CI [-5.57, -0.57], t (42) = -2.48, P=0.017 **(i)**. \**P* < 0.05; \*\**P* < 0.01; \*\*\**P* < 0.001.

However, pup calling is itself shaped by maternal care and by pup body temperature, and we did not record vocalizations in these experiments, so the basis of the faster retrieval remains undetermined. Both genotypes spent the majority of their time on the nest, both following retrieval trials and in sessions with newborn pups that had not been separated (Fig. 5c, Extended Data Fig. 7d-e). We also observed that lactating dams of both genotypes displayed similar postures while on the nest (data not shown). Pup-directed maternal behavior is therefore intact in *Avil*^ΔNtrk2^ dams; these dams spend equal amounts of time on the nest, retrieve pups at least as readily as controls, and display faster per-pup retrieval time.

### *Avil*^ΔNtrk2^ mice show reduced oxytocin neuron activity and circulating oxytocin

Given that we could rule out differences in gland function and maternal behavior, we asked whether the milk ejection reflex was disrupted. Plasma from lactating mice showed significantly less oxytocin in *Avil*^ΔNtrk2^ dams and a non-significant trend toward lower prolactin (Fig. 5d, Extended Data Fig. 8); both are known to be released acutely in response to suckling. Other hormones were unchanged (Extended Data Fig. 8).

To further corroborate this difference in circulating oxytocin levels, we next recorded activity of oxytocinergic neurons in the hypothalamus during lactation, in experimental and control mothers. Decades of work, from dairy animals to rodents, has revealed that oxytocin neurons are activated in concert during suckling, triggering large intermittent boluses of oxytocin secreted into the bloodstream, which then act on the mammary gland to eject milk^10,43–46^. Here, we recorded OT^PVH^ neuron activity by fiber photometry in freely moving lactating dams, weighing pups before and after each one-hour session and annotating behavior in video recordings (Fig. 5e-g). Across 2–5 sessions per litter, matched for pup age and number, litters of *Avil*^ΔNtrk2^ dams gained significantly less mass, with some losing mass over the session (Fig. 5h). *Avil*^ΔNtrk2^ dams showed significantly fewer OT^PVH^ GCaMP peaks averaged across sessions (Fig. 5i), while peak shape was unchanged (Fig. 5j); rejected peaks occurred equally across genotypes and likely reflect artifacts (Extended Data Fig. 9b-c). All peaks in both groups occurred while the dam was on the nest, consistent with suckling-associated events (Extended Data Fig. 9d), and peak number trended upward with pup age (Extended Data Fig. 9e), similar to the population dynamics of OT^PVH^ neurons observed in single-cell recordings^47^. In both genotypes, peak number correlated positively with pup mass gain (Extended Data Fig. 9f), indicating the gland remained responsive to oxytocin. Deletion of TrkB in peripheral neurons therefore diminishes oxytocinergic signaling during nursing and disrupts milk letdown (Extended Data Fig. 10).

## DISCUSSION

Here we define sensory innervation of the lactating mammary gland and identify afferent neurons required for the milk ejection reflex. We find that innervation is regionally organized, with CGRP⁺Smr2⁺ Aδ HTMRs densely innervating the nipple, and TrkB⁺ LTMRs more densely innervating the lactiferous ducts. Deletion of *Ntrk2* in peripheral neurons eliminates FM1-43^+^ and S100b^+^ duct innervation and produces a substantial lactation defect, with reduced oxytocin neuron activity in the PVH, reduced circulating oxytocin, milk accumulation within alveoli, and markedly impaired milk transfer to offspring. Because gland development, milk production, myoepithelial contractility, and maternal behavior are all preserved in these animals, the cause of the defect is most consistent with loss of duct-innervating afferents rather than to any downstream step in the reflex. These results establish the mammary gland as a sensory organ and identify, at least in part, the long-sought afferent arm of a circuit that has been described functionally for over a century.

Our data suggest that the two densely innervated compartments of the gland serve distinct purposes. The Aδ HTMRs subset of neurons that we mapped in the nipple have been shown to be activated only by intense, potentially damaging forces in other contexts^31^, consistent with a protective role during nursing, although their function in the nipple requires further investigation. Additionally, we observe other sensory subsets present in the nipple whose potential functions in lactation remain undefined (data not shown). The duct, by contrast, is innervated by TrkB^+^ LTMRs. The localization of these touch neurons that are critical for lactation was surprising to us, since the nipple is the site of direct contact with the offspring, and has long been assumed to be where the suckling stimulus is transduced. Although we cannot rule out a contribution for nipple-innervating touch neurons in lactation, our findings suggest the proximal duct is involved in sensing of the suckling cue and that movement in this region may more faithfully report the mechanical events of robust suckling and milk removal. In humans, a “proper” breastfeeding latch can help remedy breastfeeding challenges^48^, and based on its physicality, it appears this may better engage proximal ductal mechanosensors. In addition, it might be unproductive to have the sparse nipple-innervating low-threshold mechanosensory neurons we observe trigger the milk ejection reflex since they are likely to be activated frequently by touch that occurs outside of nursing. Thus, occupying this deeper position within the duct might ensure that milk, which is metabolically costly to produce, is released only during genuine suckling.

Although litters reared by *Avil*^ΔNtrk2^ dams gain substantially less mass, they do ingest some milk, survive to weaning, and their oxytocin neuron high-frequency burst numbers are reduced but not lost. This incompletely penetrant phenotype may be due to a number of possibilities. First, there may be additional sensory populations innervating the gland not dependent on TrkB that contribute to suckling detection, including the sparse FM1-43x⁺ projections that remain in the nipple in *Avil*^ΔNtrk2^ dams. These may include Aβ-LTMRs, a subset of which express TrkB^36,49^. Moreover, C-fiber mechanoreceptors implicated in social touch, such as TH^+^Tafa4^+^ or Mrgprb4^+^ neurons^50–52^, could also contribute to induction of the milk ejection reflex. Second, oxytocin release and milk ejection often become conditioned to non-tactile stimuli, such as to olfactory, auditory, and visual cues^12,44^, and pup calls and baby cries are known to influence oxytocin neuron activity^12,41,53^. Thus, non-tactile activation of the oxytocin system could help partially sustain the reflex. Third, given that TrkB^+^ LTMRS are lost during development in *Avil*^ΔNtrk2^ mice^33^, compensatory mechanisms may have resulted and lead to altered gland innervation. Silencing or depleting TrkB^+^ neurons in adulthood will help clarify this possibility.

A striking feature of the milk ejection reflex is the conversion of continuous peripheral input into brief, synchronized, highly stereotyped bursts of oxytocin neuron activity^43^. This transformation is unusual; unlike most sensory-driven reflexes, in which output scales with input, this circuit converts a sustained suckling stimulus into discrete neuroendocrine events separated by minutes. Our finding that burst frequency is reduced while burst waveform is unchanged suggests that TrkB⁺ afferents influence how often this central pattern is engaged rather than how it is generated. Our identification of TrkB^+^ neurons allows for the genetic access needed to address this directly. Optogenetically driving mammary afferents while recording OT^PVH^ activity may elucidate how patterns of peripheral activation are converted into pulsatile activity. Where these afferents terminate in the spinal cord, and how their activity reaches the hypothalamus, remain open questions central to understanding how a peripheral mechanical signal is converted to pulsatile hypothalamic outputs.

Lactation is a near-universal feature of adult female mammalian physiology, yet it is achieved through diverse anatomy, with considerable variability in both mammary gland and offspring mouth structures across mammals^20^. This raises the question of how conserved the mechanosensory innervation we describe here is in other species. The forces generated during suckling may differ with these structures, and the afferents that detect them may have diverged accordingly. Determining which features of this circuit are shared could elucidate and confirm fundamental aspects of the neurobiology of lactation.

This work suggests that peripheral sensory signals from the gland may shape the maternal brain and maternal physiology more broadly than only supporting milk letdown. Production of oxytocin and prolactin, which are released in response to suckling and are reduced in our model, can further influence maternal behavior, metabolism, and affective state^13,42,43^. Additionally, understanding what other circuits these afferents may engage will help improve our understanding of the maternal brain and potentially of lactational physiology more broadly.

In humans, lactation is often associated with many challenges, such as insufficient milk transfer, unplanned early cessation, pain, mastitis, and other inflammation of the breast^48,54,55^. It is possible some of the cell types identified in this work may contribute to these challenges. For instance, investigating whether TrkB^+^ neurons and BDNF expression are relevant in the context of the human milk ejection reflex may uncover mutations or therapeutic opportunities that alter milk letdown. Additionally, studying how nociceptive populations, such as Smr2^+^ Aδ-HTMRs described here, drive lactation-associated pain may uncover improved pain treatments. A better understanding of the molecular and cellular identity and function of sensory neurons in the mammary gland, and how they sense and respond to their environments, will open up new areas of clinically relevant research and allow for better support of the mother-infant dyad.

## MATERIALS AND METHODS

### Mice

All animal procedures were approved by the Institutional Animal Care and Use Committee of Columbia University and performed in accordance with institutional guidelines. Mice were maintained on a 12 h light/dark cycle with ad libitum access to food and water. The following strains were used: C57BL/6J (JAX 000664), *Advillin*^Cre^ (JAX 032536), *Smr2*^Cre^ (JAX 039562; backcrossed to C57BL/6 for five generations), *Slc17a6*^Cre^ (JAX 028863), *Rosa26*^Ai^^14^ (*Rosa26*^LSL-tdTomato^; JAX 007914), and *Ntrk2*^2A-Cre^ (JAX 039261)^56^. *Ntrk2*^Flox^ mice were shared from the laboratory of Dr. David Ginty. For all lactation experiments, females were paired with C57BL/6J males and studied during their first litter unless otherwise indicated. Litters were culled to 8 mice at birth for milk acquisition assays, otherwise pup numbers are indicated. TrkB^FL^ null alleles (“^N^”) in biopsied toes were tested for and were routinely observed and noted across littermates; full null alleles are neonatally lethal, so the deletion was only partial. Therefore, we used littermate control (*Ntrk2*^F/N^) and experimental (*Avil*^ΔNtrk2^) animals for our studies.

### Fiber photometry surgeries

8–12-week-old female *Ntrk2*^F/N^ and *Avil^Δ^*^Ntrk2^ mice were treated with meloxicam and Buprenorphine XR before surgery began. Mice were anesthetized and maintained using ∼2% isoflurane with oxygen on a warmed platform on a stereotax. After shaving and sterilizing, skull was exposed and leveled. A hole was drilled and 200 nL pAAV-OTp-GCaMP8f (BrainVTA) was injected unilaterally into PVH (relative to Bregma: -0.72 A/P, 0.12 M/L, -4.7 D/V relative to skull surface) using a Hamilton syringe. An optic fiber (Doric, #MFC_200/250-0.66_6mm_MF1.25_FLT) was implanted 100 μm above injection site. Metabond cement (Parkell) was used to bond fiber to the skull. Mice were given 1 week to recover from surgery before being set up in breeding pairs. Meloxicam was administered 24 and 48 hours after surgery during post-operative monitoring.

### Intraductal injections and retrograde tracing

Lactating mice were anesthetized and maintained using ∼2% isoflurane with oxygen on a heating pad. Each nipple was grasped with forceps, and 2 μL of 2% WGA was injected into the nipple duct with a 33G needle on a 5 μL Hamilton syringe. Mice were not returned to their litters after injection to ensure the dye remained in the gland and tissue was harvested 4-7 days later. Injection accuracy was confirmed in pilot experiments using blue dye, with tissue harvested on the same day as injection (Extended Data Fig. 2a).

### In vivo labeling with FM1-43x

Mice were weighed and appropriate volume of 1.12 mg/kg dose of FM1-43x (Thermo Scientific, #F35355) in saline was injected intraperitoneally. Dye was incubated in live mice, with or without litters if lactating, for either 2 or 20 h depending on the experiment (indicated in figure legends) before mice were euthanized via perfusion with 4% PFA. Samples were processed, stained, and imaged in parallel using identical acquisition settings.

### Weighing, measuring milk spots, and fostering litters

#### Weighing pups

Pregnant mice and litters were checked every 24h; the first day pups were observed was recorded as postnatal day 0. Pups were weighed at the same time of day on a digital balance each day from birth through postnatal day 7, and again at weaning on postnatal day 21. Litter size was recorded at birth and at each weighing, and any pup found dead was noted. Pups were returned to the nest immediately after weighing, and total handling time was kept under 1 min per litter. For analysis, the per-pup mass within a litter was averaged, and each litter contributed a single value.

#### Milk spot assessment

In newborn pups, pups were placed in a petri dish on a white background and photographed on their side to allow the milk spot to be observed. Images were analyzed in FIJI: milk spots were outlined manually and scale was set using the width of the petri dish. Area per pup was calculated per litter in mm^2^.

#### Cross-fostering

Litters born to *Ntrk2*^F/N^ and *Avil*^ΔNtrk2^ dams within 2 days of each other were used. Pups were weighed and a subset of each litter was transferred to the opposite dam while the remaining siblings stayed with the birth dam. Fostered and retained pups were distinguished by toe cut. Similar size litters were used. To reduce rejection, nest material from the recipient cage was rubbed on transferred pups. Fostering was performed within postnatal day 1-3. Pups were weighed the day of transfer (fostering day 0) and on fostering day 10, and the mass of fostered pups is expressed relative to siblings remaining with the birth dam. Three fostered litters were analyzed per direction.

### Milk acquisition assay

To measure milk transfer over a defined nursing interval, litters were culled to 8 pups at birth. Each litter underwent one session per day, two days apart if second session occurred, with no more than 2 sessions per mouse shown, that fell on either postnatal day 9, 10, 11, or 12. Pups were identified via toe cut and were removed from the cage and housed separately in a clean cage with some home nest material to provide familiar scent without disturbing the home cage nest and a heating pad underneath to maintain body temperature. After 2h of separation, each pup was weighed individually to obtain pre-nursing mass. The pups and the small amount of nest material taken was returned to the home cage where the dam was, and were allowed to nurse undisturbed for 1 h, after which each pup was weighed again to obtain a post-nursing mass. Mass gain per pup was calculated as the difference between post- and pre-nursing mass and averaged across the litter, generating one value per session. Assays were performed at a consistent time of day beginning in the late morning. Cages were not changed on day of testing, and food and water were available to the dam throughout.

### Maternal behavior assays

#### Pup retrieval

Retrieval behavior was assessed for the first trial which occurred sometime between postnatal day 2 to 9, and in a subsequent session occurring between postnatal day 4 to 11, with *Ntrk2*^F/N^ and *Avil*^ΔNtrk2^ dams. Testing was performed in the home cage in ambient lighting during the light phase, with the lid off to permit video recording from both above and the side. The dam remained in the home cage, and pups were removed and maintained in a dish with some home cage bedding in an incubator maintained at 32°C. At the end of the separation, the recording began and then pups were returned to the home cage outside of the nest, with recording continuing until 1h had elapsed.

#### Time spent on nest

For sessions with retrieval, video was recorded for 1h to allow for calculation of this value. For sessions assessing nest occupancy without preceding separation, dams and litters at postnatal days 0-3 were left undisturbed and recorded for 1h with no manipulation.

#### Behavioral analysis

Videos taken of 1h sessions, with top-down and cage side points of view using a mirror, were scored manually in BORIS by an experimenter blinded to genotype. For pup retrieval, scored behaviors were: each pup pickup, each pup placed in nest, and dam present in nest. Latency to first pickup was defined as the interval between placement of the first pup in the cage and the first pup pickup. Average retrieval time per pup was calculated as the total time from first pup placed to the return of the last pup to the nest, divided by the number of pups. Percent time on nest was calculated as the time the dam spent in the nest divided by the total observation period, measured either from the start of the session (for sessions without preceding separation) or from the time the final pup was returned to the nest until the end of the 1 h session. Experimenter also noted appearances of dam postures and stillness during nursing across videos.

#### Fiber photometry data acquisition

After surgerized mice gave birth, no earlier than 4 weeks after surgery, 1h recording sessions were performed. Zirconia sleeves (Doric) were used to connect optic fiber implant to the patch cord. Signals were recorded using a real-time processor (RZ10X, TDT) and extracted in real time using Synapse software (TDT). A 465nm LED was used to excite GCaMP and a 405nm LED was used as an isosbestic control to account for changes in fluorescence due to photobleaching and movement. Signals were acquired at 1017 Hz. Each litter was recorded for multiple sessions every ∼4 days for the first two weeks of lactation. Each litter’s sessions were treated as separate points. WT 2-5 sessions, KO 3-4 sessions per litter; 8 litters, 5 mice (*Ntrk2*^F/N^), 4 litters, 2 mice (*Avil*^ΔNtrk2^).

### Fiber photometry analysis

#### Signal processing

GCaMP8f (465 nm) and isosbestic (405 nm) signals from PVN oxytocin neurons were recorded with a TDT fiber photometry system and imported into MATLAB with TDTbin2mat. The first and last 10 s of each recording were removed to exclude LED onset and offset artifacts, and analysis was limited to the first 3,600 s. The 405 nm signal was fit to the 465 nm signal by least-squares linear regression over the whole trimmed recording, and the fitted 405 nm signal was subtracted from the 465 nm signal and divided by the fitted 405 nm signal: ΔF/F = 100 × (465 nm − fitted 405 nm) / fitted 405 nm, in percent to correct for motion and photobleaching and normalizes for differences in signal brightness between mice. ΔF/F was then centered on its mean between 500 and 600 s of the recording. Behavior was scored in BORIS. Three behaviors are shown: First pup placed and Pup pickup (point events, dashed vertical lines) and Mom in nest (state events, shaded intervals).

#### Candidate peaks

For detection, a slow baseline (60 s moving median) was subtracted from ΔF/F. Noise was estimated for each recording as 1.4826 × the median absolute deviation of this baseline-subtracted signal, a robust estimate of the standard deviation. A candidate peak was an upward crossing of a per-recording threshold of 5.5 × noise SD. Because the threshold is set in units of each recording’s own noise, it does not depend on the scale of the signal. A new candidate peak was started only after the signal (smoothed over 0.25 s) had fallen below half the threshold and at least 2 s had passed. The threshold multiplier was chosen by comparing automated counts at 3 to 8 × noise SD with hand counts from 45 sessions and taking the value with the lowest mean absolute error.

#### Shape filter

Each peak’s shape was taken from 3 s before to 8 s after its peak, smoothed and resampled to 50 Hz, baseline-subtracted (median of −3 to −1 s) and scaled to a peak of 1. For each dam, a template was built as the median shape of her clear peaks (amplitude at least 2 × threshold and at least 0.25 s wide at half height), pooled across all her recordings and litters. Two dams with fewer than 5 clear peaks used a template pooled across all dams. A candidate peak was counted only if its shape correlated with the template at Pearson r ≥ 0.60 (from −2 to +6 s) and it was at least 0.25 s wide at half height. A 30 s refractory period was then applied among accepted peaks.

#### Peaks per litter analysis

Peak counts per session were analyzed with a linear mixed-effects model (MATLAB R2025b, fitlme) with genotype and postpartum day as fixed effects and a random intercept for litter, to account for repeated recordings from the same litter. Models were fit by maximum likelihood; fixed-effect estimates are reported with 95% confidence intervals and residual degrees of freedom. The contribution of genotype was additionally assessed by likelihood ratio test against a model containing postpartum day alone. Because peak counts are non-negative integers, the analysis was repeated with a Poisson generalized linear mixed-effects model (fitglme, log link) with the same fixed and random effects; the two models gave concordant results and the linear model is reported. Recordings derived from 8 litters from 5 *Ntrk2*^F/N^ dams and 4 litters from 2 *Avil*^ΔNtrk2^ dams.

#### Peri-peak average across sessions

The peri-peak plot shows the average ΔF/F around peak onset for each genotype. For every counted peak, ΔF/F was extracted from 3 s before to 8 s after peak onset (the threshold crossing). Peaks were averaged within each recording to give a session mean. Session means were averaged within each litter, using only sessions with at least one counted peak. The plotted line is the average peri-peak of litter means for each genotype, and the shaded band is ± SEM across litters.

#### OT peaks on vs off the nest

All counted peaks occurred while the dam was on the nest, although dams spent about 83% of session time there in both genotypes. A peak was classed as on-nest if its onset (threshold crossing) fell within a BORIS-scored Mom in nest interval, and off-nest otherwise.

#### OT peaks per session vs pup age

Each dot is one session, colored by genotype. Pup age is days since the litter’s birth date (day of birth = postpartum day 0), from 0 to 15 days. Spearman rank correlation, with WT and KO sessions pooled. This test treats each session as independent, although each litter contributes several sessions. A linear mixed-effects model of peaks per session with genotype and postpartum day as fixed effects and a random intercept per litter gave an increase of 0.5 peaks per day (95% CI 0.3 to 0.7, p < 0.0001). The slope did not differ between genotypes (p = 0.91).

#### Pup weight change vs OT peaks during the session

The whole litter was weighed immediately before and after each recording session. Weight change per pup = (weight after − weight before) / number of pups, in mg. In 7 sessions the litter had no preceding separation when the pups were between day 0 and day 3 of age; for the rest, recording was preceded by 1 h separation of litter from the dam. Sessions from 12 litters with both weights and peak counts. Each dot is one session, colored by genotype. Each line is an ordinary least-squares fit through that genotype’s sessions, drawn for display. Linear mixed-effects model of weight change per pup with peaks, genotype, peaks × genotype and pup age as fixed effects and a random intercept per litter. Each additional peak was associated with about 7 mg more gain per pup, and the slope did not differ between genotypes (peaks × genotype p = 0.64). Correlation across sessions: Pearson r = 0.67, p < 0.0001 (n = 42 sessions). Partial correlation controlling for pup age: r = 0.66, p < 0.0001. Correlation within litters: Repeated-measures correlation with litter as subject^57^: r = 0.73, p < 0.0001 (df = 29). Within WT: r = 0.69, p = 0.001 (df = 17); within KO: r = 0.86, p < 0.001 (df = 11).

#### Plasma collection and measurements

Lactating mice were kept with their litters until time of euthanasia. Mice were anesthetized using isoflurane and cardiac puncture was performed. Blood was harvested and transferred to chilled EDTA-coated tubes. Blood was spun at 4C 1000 rcf for 15 minutes. Plasma supernatant was collected and stored at -80C. Plasma was thawed, split, and run in duplicate or triplicate in each of three multiplexing assays. The first measured oxytocin (MILLIPLEX® Mouse Neuropeptide Magnetic Bead Panel Cat. # RMNPMAG-83K, MilliporeSigma, Burlington, Massachusetts, USA), the second measured ACTH, BDNF, FSH, LH, and prolactin (MILLIPLEX® Mouse Pituitary Magnetic Bead Panel Cat. # MPTMAG-49K, MilliporeSigma, Burlington, Massachusetts, USA.), and the third measured Cortisol, Estradiol, Progesterone, Testosterone, T3, and T4 (MILLIPLEX® Multi-Species Hormone Magnetic Bead Panel Cat. # MSHMAG-21K, MilliporeSigma, Burlington, Massachusetts, USA). The multiplexing analysis was performed by Eve Technologies Corporation (Calgary, Alberta, Canada) using the Luminex® 200™ system (Luminex Corporation/DiaSorin, Saluggia, Italy) with Bio-Plex Manager™ software (Bio-Rad Laboratories Inc., Hercules, California, USA).

#### Tissue harvest and processing

For fixed tissue: mice were deeply anesthetized with isoflurane and transcardially perfused with PBS followed by 4% paraformaldehyde (PFA) in PBS. Mammary glands with the nipple intact, dorsal root ganglia, and brains were dissected and post-fixed in 4% PFA overnight at 4 °C. Tissue was washed in PBS, cryoprotected in 30% sucrose in PBS for at least 24 h at 4 °C, embedded in OCT, frozen, and stored at −80 °C. The day before cryostat sectioning, samples were transferred to −20 °C. During sectioning, brain and mammary gland samples were sectioned at 100 µm and dorsal root ganglia samples were sectioned at 30 µm unless otherwise indicated and immediately mounted on Colorfrost Plus™microscope slides (Cat#22230890), after which they dried for 1 h. Slides were then stored at −20 °C until staining.

#### Immunofluorescence

Sections were brought to room temperature for at least 1 h, then rehydrated in PBS for 10 min, blocked for 30 min at room temperature in blocking buffer (PBS with 5% serum, 1% BSA, and 0.3% Triton X-100), and incubated with primary antibodies in blocking buffer overnight at 4 °C in a humidified chamber. Sections were washed 3 × 5 min in PBS, incubated with secondary antibodies in PBS for 1 h at room temperature, counterstained with Hoechst 33258 (Invitrogen, #H3569, 1:5000), washed, and mounted in Fluoromount G (Invitrogen #00-4958-02) with #1.5 coverslip (Corning, #12-553-468).

#### Antibodies

Rabbit anti-βIII-tubulin (polyclonal, Abcam #ab18207, 1:500), rabbit anti-CGRP (Immunostar, RRID AB_572217, 1:500), rabbit anti-S100b (1:200, Abcam #ab52642), CD326 (EpCAM) (G8.8, AF488, BD #567664, 1:200), alpha-smooth muscle actin (1A4, eF660, eBioscience #50-112-4530, 1:200) α-casein (D-12, AF647, Santa Cruz Biotechnology #sc-365929, 1:200). Secondary: goat anti-rabbit AF647 (Thermo Scientific, #A32722, 1:1000)

#### Immunofluorescence quantifications

To calculate brightness of FM1-43x (Extended Data Fig. 3a), images taken of the duct, nipple, and hair follicle with identical parameters and that were showing maximum projection were used. Using ImageJ, each fluorescent fiber in the field of view was traced with the line tool with 20 width, and the mean signal was calculated. For each tissue, 2-5 fields of view were used, showing average per mouse. To calculate mean signal of α-casein staining (Fig. 4d), images were taken using identical parameters of alveoli in lactating *Ntrk2*^F/N^ and *Avil*^ΔNtrk2^ mice. For each field of view, 20 alveoli were traced using the EpCAM channel alone to define alveoli as having a center cross-section with blank area in the middle. The mean signal in the α-casein channel was then calculated and averaged across alveoli for each field of view, and each field of view was averaged across one mouse.

### RIMS (Refractory Index Matching Solution) tissue clearing

DRGs were harvested from PFA-perfused TrkB^tdT^ or Smr2^tdT^ mice injected with FM-143x or TrkB^tdT^ mice injected with WGA to the mammary glands and post-fixed overnight in 4% PFA, washed in PBS, and transferred to RIMS (80% Histodenz, 0.02M PB, 0.1% tween-20, 0.01% sodium azide) for at least 2 h at 4°C prior to imaging. DRGs were immersed in RIMS in silicone molds on glass slide for imaging on spinning disc confocal microscope. Samples were imaged with 10X objective, taking 2.5 um z-stacks. For analysis, cells were counted on a z-stack taken every 50 um.

#### Hematoxylin & Eosin tissue preparation and staining

Mice were euthanized via CO2 and glands were harvested and placed in 4% PFA overnight at 4°C. They were then washed in PBS 3x 20 minutes and transferred to 70% ethanol. They underwent dehydration, clearing, and embedding in paraffin block. Tissue was sectioned at 4 μm and stained with hematoxylin and eosin. Slides were imaged at 40X and analyzed using QuPath software, sampling 20 regions per gland and noting the tissue appearance. Total of 2 glands per mouse, 3 mice per state were analyzed.

#### Fluorescence *in-situ* hybridization

DRG and brain tissues were harvested and processed as described above for immunohistochemistry. Tissue was sliced in serial sections at a thickness of 16µm and immediately mounted onto Colorfrost Plus™microscope slides (Cat#22230890). The slides were left in -20°C for 1h to improve tissue adhesion before storing at -80°C. RNA expression was detected using RNAscope™ Multiplex Fluorescent ISH Kit v2 (Cat#323100). Probes for *Ntrk2*, *Calb1, Piezo2* were commercially available through ACDBio: RNAscope™ Probe-Mm-*Ntrk2*-C1 (Cat#423611), Probe-Mm-*Calb1*-C2 (Cat#428431), Probe-Mm-*Piezo2*-C2 (Cat#400191). The probe for *Ntrk2* consisted of 20 ZZ probe pairs based on 668-1582 bp region of the *Ntrk2* reference sequence for *Mus musculus* (accession NM_008745.3). The probe for *Calb1* consisted of 20 ZZ pairs based on region 244-1358 bp of mouse *Calb1* sequence (accession NM_009788.4). The probe for *Piezo2* consisted of 20 ZZ pairs based on region 983-1920bp of mouse *Piezo2* sequence (accession: NM_001039485.4). *In-situ* hybridization was performed following kit instructions, with a note that brain and DRG samples were pretreated with Protease III and IV digestion, respectively. Images were captured using an Inverted W1-Yokogawa spinning disk confocal microscope at 20x objective lens and lasers 405nm (DAPI)/561nm (*Piezo2* and *Calb1)/*647nm (*Ntrk2*) with appropriate filter settings. The maximum intensity projection was generated from z stacks.

#### *Ex vivo* mammary gland contraction assay

Mammary glands were harvested fresh from lactating dams and minced to approximately 1 mm³ pieces in mammary gland growth media (DMEM:F12, 5% FBS, ITS media supplement, gentamicin (50 ug/mL), penicillin (100 U/mL), streptomycin (100 ug/mL)). Pieces were stained with CellTracker Green Dye (4 μM, ThermoFisher #C7025) for 30 min at 37°C according to manufacturer’s instructions, washed in HBSS, and plated in glass-bottom dishes in 1 mL HBSS with calcium^58^. Keeping sample at 37C in a warming chamber, imaging was performed on a spinning-disc confocal microscope over 80 µm depth at 5 µm z-steps, acquiring one volume every 5 s for 6 min, with oxytocin (50 nM, Millipore #O3251-1000IU) added at 15 s. Alveolar cross-sectional area was quantified in ImageJ; each alveolus was traced by hand at the beginning and end of the recording session, and the change in area was calculated for seven alveoli per field of view, two fields of view per gland, averaged together for one mouse.

#### Flow cytometry

Mammary glands were weighed, minced, and digested in 280 U/mL collagenase type 3 and 4 μg/mL DNase I in HBSS w/o calcium and magnesium for 1 hour at 37C, mashed through a 70 µm strainer, and separated via Percoll gradient spun for 30 min at 1900 rcf with no brake. Cells were collected at the interface. Cells were blocked with FcBlock, stained with Tonbo GhostDye 510 (1:1000) for viability and antibodies against CD45 (30-F11, BioLegend #103132, PerCPCy5.5, 1:200), MHC-II (APC, 1:1500), F4/80 (BM8, BioLegend #123146, PE-TexasRed, 1:200), TCRβ (H57-597, BioLegend #109215, AF488, 1:200), CD49a (BD RRID: AB_2739815, BV421, 1:200), CD103 (BV605, 1:200), and CD8α (53-6.7, Tonbo #60-0081-U100, PE-Cy7, 1:200) for 30 min on ice in PBS + 1% BSA, washed, and acquired on a NovoCyte Penteon. Data were analyzed in NovoExpress. Lactation-associated macrophages were identified as LiveCD45^+^F4/80^+^MHC-II^+^; mammary intraepithelial lymphocytes were identified as LiveCD45^+^TCRβ^+^CD49a^+^CD103^+^. Cell numbers are reported per gram of tissue.

#### Single-nucleus multiome

Mammary glands were weighed and flash-frozen in liquid nitrogen immediately after dissection. Nuclei were isolated using the 10x Genomics Nuclei Isolation Kit, # 1000494 per manufacturer instructions. Joint single-nucleus RNA and ATAC libraries were prepared using the Chromium Next GEM Single Cell Multiome ATAC + Gene Expression kit (10x Genomics, #1000283) targeting 10,000 nuclei per each sample except for 1 nulliparous sample, which targeted 8,000 cells. Libraries were sequenced at the NYU sequencing core (Illumina NovaSeq X-Plus). Reads were aligned to the mouse genome (mm10) and quantified with Cell Ranger ARC (cellranger-arc count), run separately for each sample with the matching gene expression and ATAC FASTQs listed in a per-sample libraries file. This yielded per-sample filtered gene expression matrices, ATAC peak matrices and ATAC fragment files that share cell barcodes.

Samples comprised age-matched 3 nulliparous, 3 pregnant (E17.5-18.5), 3 lactating (day 9 and 12), and 3 involuting (day 3) C57BL/6; and 1 nulliparous and 1 lactating per genotype (day 13 WT, day 16 KO) for the KO comparison.

### Multiome analysis

#### Quality control, integration and clustering

Cell Ranger ARC filtered barcodes were retained if they had 300 to 50,000 RNA UMIs, 300 to 100,000 ATAC fragments in peaks, and less than 10% mitochondrial reads. Ambient RNA was estimated and removed per sample from the gene expression counts with SoupX (v1.6.2), using the joint clusters as the clustering input; the corrected counts were used for all differential expression analyses. After filtering, the mammary gland dataset contained 97,012 nuclei from 18 samples.

Gene expression data from all mammary gland and nipple samples were integrated together. Each sample was normalized with SCTransform (regressing percent mitochondrial reads), reduced with PCA (50 components), and integrated across batches with reciprocal PCA (Seurat v5 IntegrateLayers, RPCA, first 30 dimensions, reduced k.weight for the smallest samples). A shared nearest-neighbor graph and UMAP were built from the integrated embedding (30 dimensions), and joint clusters were called at resolution 0.3. Epithelial clusters were sub-clustered at resolution 0.6 (30 dimensions) to separate luminal subtypes. WT and KO samples were integrated into the same space and each nucleus was assigned the cluster and cell-type label of the majority of its 30 nearest neighbors among existing nuclei in the integrated space. Assignments supported by fewer than 50% of neighbors were flagged as low confidence.

#### Cell-type annotation

Clusters were annotated from canonical marker genes (Fig. S1c) and labeled using nomenclature adapted from^22^: lactocytes (subdivided into lipid synthesis, secretory/lactogenic and high casein), luminal adaptive secretory precursor cells (LASP), luminal hormone-sensing cells (LHS), and basal/myoepithelial cells (B-Myo). Non-epithelial populations were annotated as fibroblasts, adipocytes, endothelial cells, mesothelial-like cells, macrophages, T/NK lymphocytes and skeletal muscle. A cluster of poor-quality nuclei and a small group of unassigned nuclei were retained in the object but excluded from the differential and gene-set analyses.

#### ATAC processing and integration

Chromatin accessibility was quantified on one unified peak set. Counts were normalized with TF-IDF, features present in the top quartile were retained (FindTopFeatures, min.cutoff q25), and latent semantic indexing was computed by singular value decomposition. LSI component 1, which tracked sequencing depth, was excluded and components 2 to 30 were used. To remove sample-level technical effects, ATAC embeddings were corrected with Harmony using sample as the grouping variable. A weighted nearest-neighbor (WNN) graph combining the integrated RNA embedding and the Harmony-corrected ATAC embedding was used for the joint UMAPs. ATAC QC metrics (TSS enrichment, nucleosome signal and fragment counts) were computed per nucleus with Signac.

#### Differential expression

To compare physiological states in wild-type mammary gland, SoupX-corrected counts were summed per sample and cell type to form pseudobulk profiles. A cell type was tested in a comparison only if each group had at least two samples with at least 20 nuclei, and genes with fewer than 10 total counts were removed. Differential expression was tested with DESeq2 using a model with batch and state as covariates, and significantly DE genes were called with Benjamini–Hochberg adjusted P < 0.05, log2 fold change ≥ 1.

For *Avil*^ΔNtrk2^ versus *Ntrk2*^F/N^ comparisons, nuclei were compared within each cell type and state using a Wilcoxon rank-sum test (Seurat FindMarkers, SoupX-corrected counts, genes detected in at least 10% of nuclei in either group, Benjamini–Hochberg adjustment). Nuclei were restricted to the overlapping range of RNA UMI counts of the two groups (10th to 90th percentile) before testing to control for differences in sequencing depth, using only cell types with enough nuclei after matching. Thresholds were the same as above (adjusted P < 0.05, |log2 fold change| ≥ 1).

#### Differential accessibility

Peak counts were summed per sample and cell type and tested with DESeq2 using the same sample and replicate filters, model and thresholds as for RNA (peaks with fewer than 10 total counts removed). KO vs WT accessibility was tested at the single-nucleus level within each cell type and state: nuclei were restricted to the overlapping ATAC fragment-count range of the two groups (5th to 95th percentile) and compared with a logistic regression test with total ATAC counts as a latent variable (Signac/Seurat FindMarkers, test.use = "LR"; at least 30 nuclei per group, Benjamini–Hochberg adjustment). Peaks with adjusted P < 0.05 and |log2 fold change| ≥ 1 were called differentially accessible. Peaks were annotated to the nearest gene with ClosestFeature.

#### Transcription factor motif activity

Motifs from JASPAR 2020 (CORE vertebrate collection) were matched to the peak set (mm10) and per-nucleus motif deviation z-scores were computed with chromVAR (1.26.0). Deviations were calculated on a stratified subset of up to 300 nuclei per sample and cell type. Mean deviation per cell type and state (or genotype) is shown.

#### Neuron-interacting gene sets

A curated list of genes encoding neurotrophins and trophic factors, neuropeptides and their receptors, monoamine and acetylcholine receptors, neurotransmitter synthesis and transport, glutamate and GABA receptors, sensory channels and purinergic receptors, axon guidance molecules, neuronal adhesion and synaptic molecules, and neuro-immune genes was assembled from GO BP and UniProt REST categories of interest. For WT comparisons across condition, SoupX-corrected pseudobulk log2 CPM was averaged per cell type and state (at least two samples with at least 20 nuclei per group; Low quality and Unassigned nuclei excluded). Genes with fewer than 5 CPM in every cell type and state were removed. For gene-level heatmaps, each gene’s log2 CPM was centered on its mean across all cell types and states, and tiles below 5 CPM are shown in grey. For the category summary heatmap, the centered values were averaged over the genes in each category, so that every gene contributes equally.

#### Gene Ontology enrichment

Over-representation analysis of GO biological process terms was performed with clusterProfiler (v.4.12.0) (enrichGO, org.Mm.eg.db, Benjamini–Hochberg adjusted P < 0.05, gene sets of 10 to 500 genes) on up- and down-regulated genes separately for each cell type and comparison, using all genes tested in that comparison as the background. Gene lists were capped at the 1,000 most significant genes and lists shorter than 10 genes were skipped.

#### Statistics

Data are presented as mean ± SEM. Comparisons between two groups used unpaired Welch’s *t*-tests; daily pup mass trajectories were analyzed by two-way ANOVA. Statistical tests, sample sizes, and the unit of replication for each experiment are specified in the figure legends. Analyses were performed in GraphPad Prism 10 and MATLAB R2025b. Significance thresholds: *p < 0.05, **p < 0.01, ***p < 0.001, ****p < 0.0001.

## ACKNOWLEDGEMENTS

We thank members of the Abdus-Saboor lab for helpful comments on this work and manuscript. We would like to thank Zuckerman Institute’s Cellular Imaging platform for instrument use and technical advice, the CSCI Flow Cytometry VP&S Scientific Platform for instrument use, and the Molecular Pathology Core at Columbia University for performing H&E tissue processing, staining, and imaging. We also acknowledge Eve Technologies Corporation (Calgary, AB, Canada) for performing the multiplex laser bead assays used in this study. We thank the lab of Dr. David Ginty for sharing *Ntrk2*^FL^ mice with us. We thank Matteo Farinella for drawing schematics. Fig. 1f and Extended Data Fig. 1a created in BioRender. Nixon, B. (2026) https://BioRender.com/jlc71qe

## AUTHOR CONTRIBUTIONS

BGN and IAS conceptualized the project and prepared the manuscript with input from all authors. BGN performed and analyzed all experiments except for the following: IS assisted with fiber photometry surgeries and some recordings, VB analyzed maternal behavior videos and assisted with tissue collection, SF analyzed multiome datasets, YWT performed FISH experiments, AMZ assisted with tissue collection and mouse generation, and IS and AZ assisted with fiber photometry experimental design and analysis pipelines.

## DATA AND CODE AVAILABILITY

All data supporting the findings of this study are available upon request and will be submitted to Dryad.

## SUPPLEMENTAL MATERIALS

**Extended Data Figure 1.**
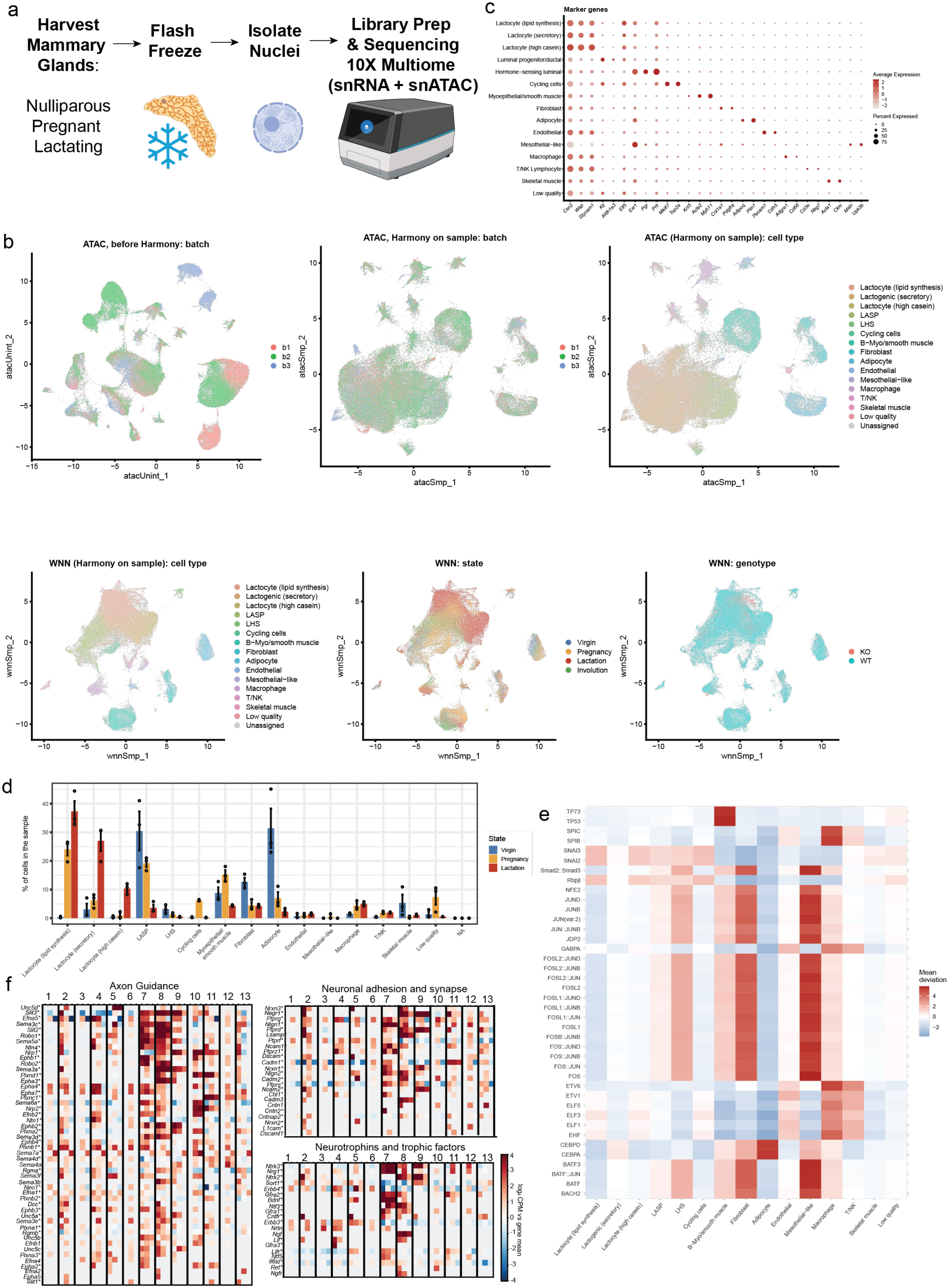
| Single-nucleus multiome of nulliparous, pregnant, and lactating mouse mammary glands. (*Related to* Fig. 1) **(a)** Experimental schematic showing sample groups and tissue processing. **(b)** Weighted nearest neighbor integration and Harmony batch correction across samples. **(c)** Marker gene expression defining each cluster. **(d)** Abundance of each cluster across physiological states. **(e)** Transcription factor motif enrichment by cell type. **(f)** Expression of individual genes within the neuron-interacting gene sets shown in Fig. 1d, by cell type and state. *n* = 3 nulliparous, 3 pregnant day E17.5-E18.5, and 3 lactating (days 9 and 12) C57Bl/6 females; 97,012 nuclei passing quality control.

**Extended Data Figure 2.**
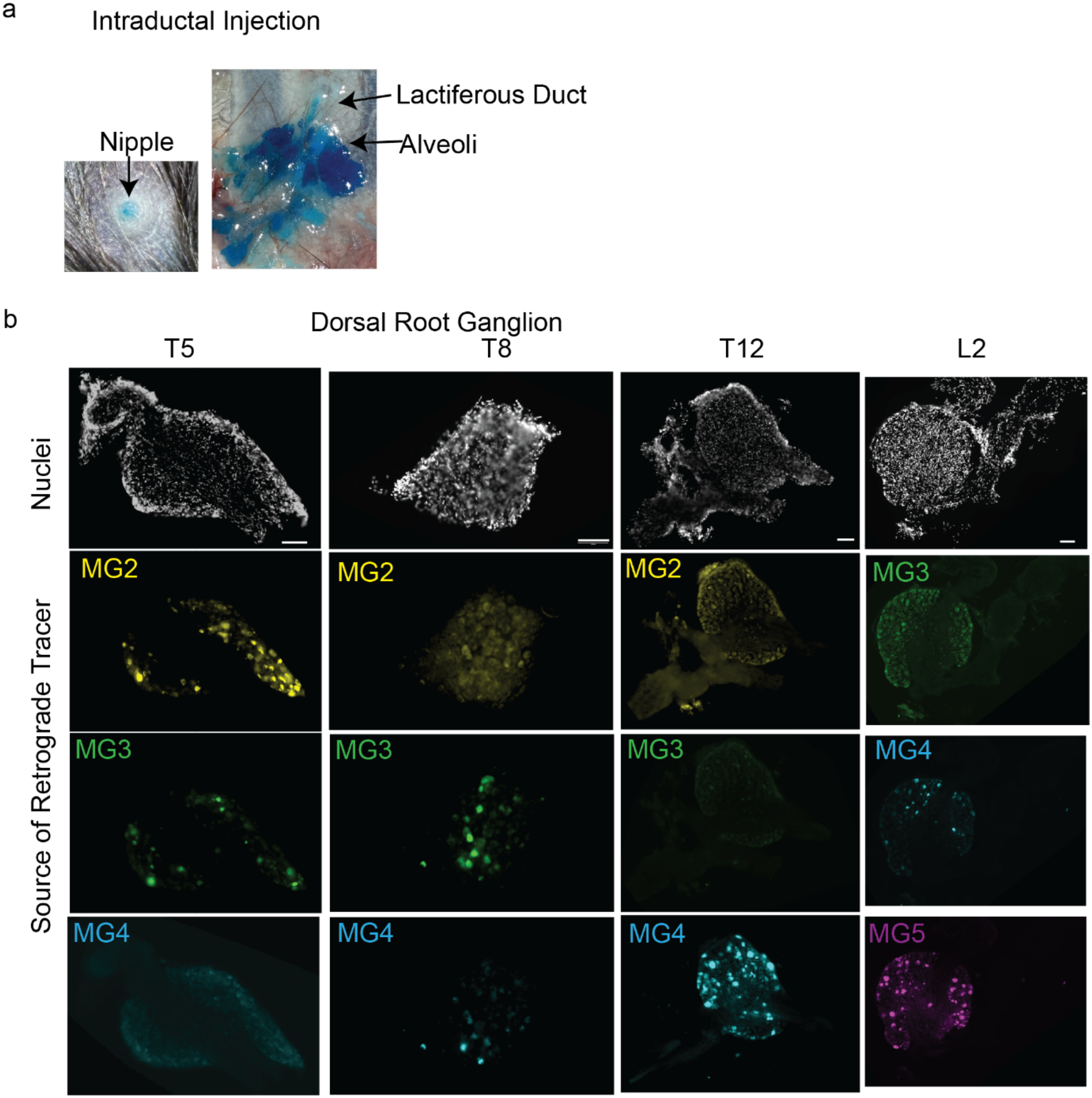
| Intraductal retrograde tracing from the mammary gland to the dorsal root ganglia. (*Related to* Fig. 1) **(a)** Image showing intraductal injection into lactating mammary gland using blue dye, which is visible in the nipple, lactiferous duct, and alveoli. **(b)** Representative images of individual DRGs (T=thoracic, L=lumbar), showing the three colors of the three tracers injected into three different MGs in lactating mice, along with nuclei (Hoechst dye). Which MG served as the source of the injection for each tracer is indicated. Images are maximum projections; scale bar, 100 μm.

**Extended Data Figure 3.**
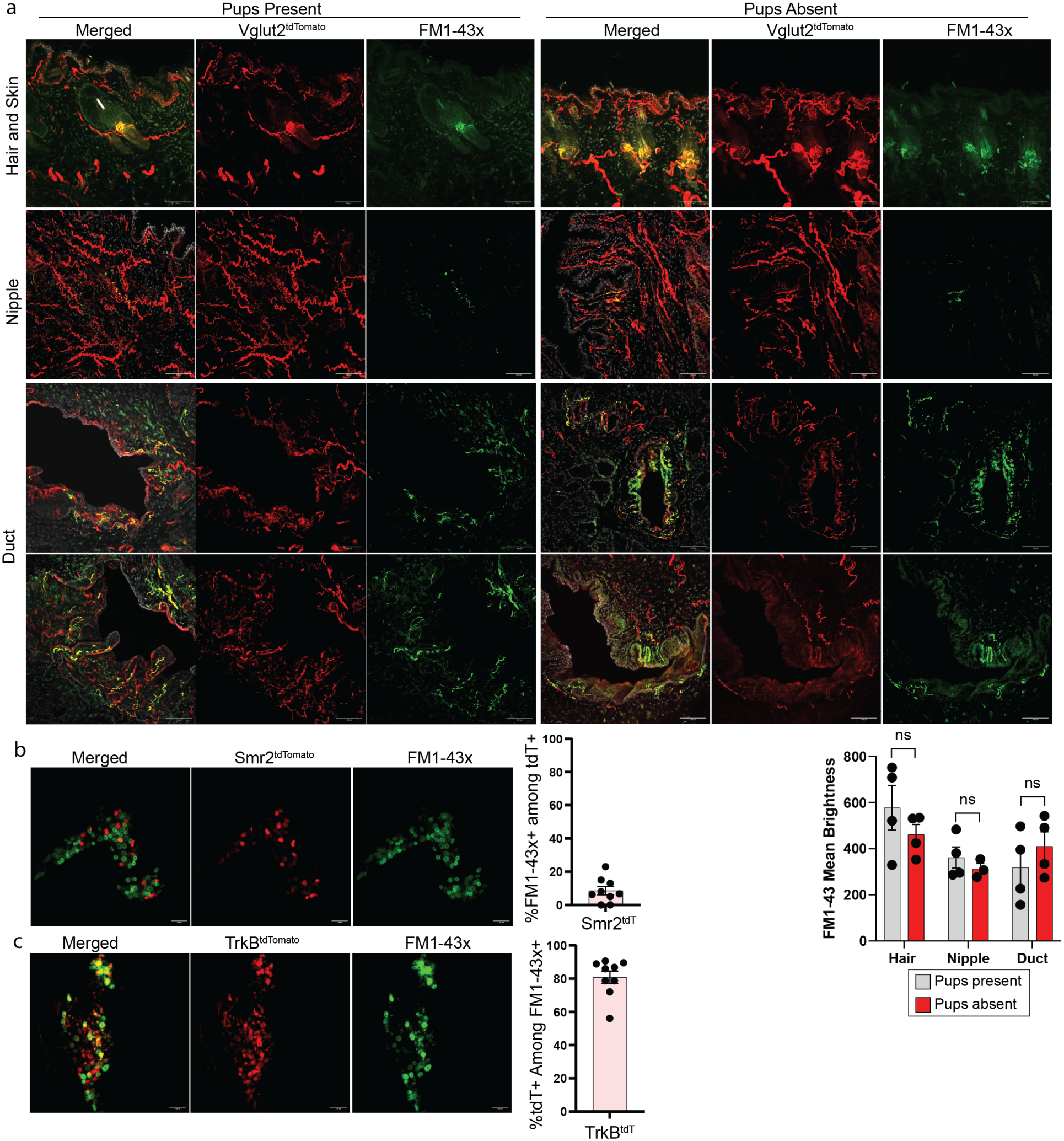
| FM1-43x labeling of mammary gland-innervating sensory neurons. (*Related to* Fig. 2) **(a)** FM1-43x labeling in lactating mammary glands of Vglut2^tdT^ mice with pups present (left, gray bars) or removed from the cage (right, red bars). Merge with nuclei (Hoechst, gray, left), tdT (red, center), FM1-43x (green, right). Hair follicles (top row), nipple (second row), and two example lactiferous ducts (rows 3–4) are shown. Mice received FM1-43x intraperitoneally and were perfused 2 h later; all samples were processed, stained, and imaged in parallel using identical acquisition settings. Quantification across mice shown below, right. **(b, c)** Proportion of FM1-43x⁺ DRG neurons co-expressing tdT in lactating **(b)** Smr2 ^tdT^ and **(c)** TrkB^tdT^ mice, injected intraperitoneally with FM1-43x and maintained with their litters for 20 h before harvest. Few Smr2⁺ neurons are FM1-43x⁺, whereas most FM1-43x⁺ neurons are TrkB⁺. Images are maximum projections; scale bar, 100 μm. Data are mean ± SEM. In **a**, each point is one mouse. In **b, c,** each point is one lumbar DRG (2–4 DRGs per mouse; *n* = 3 mice). Statistics: unpaired Welch’s *t*-test (**a**).

**Extended Data Figure 4.**
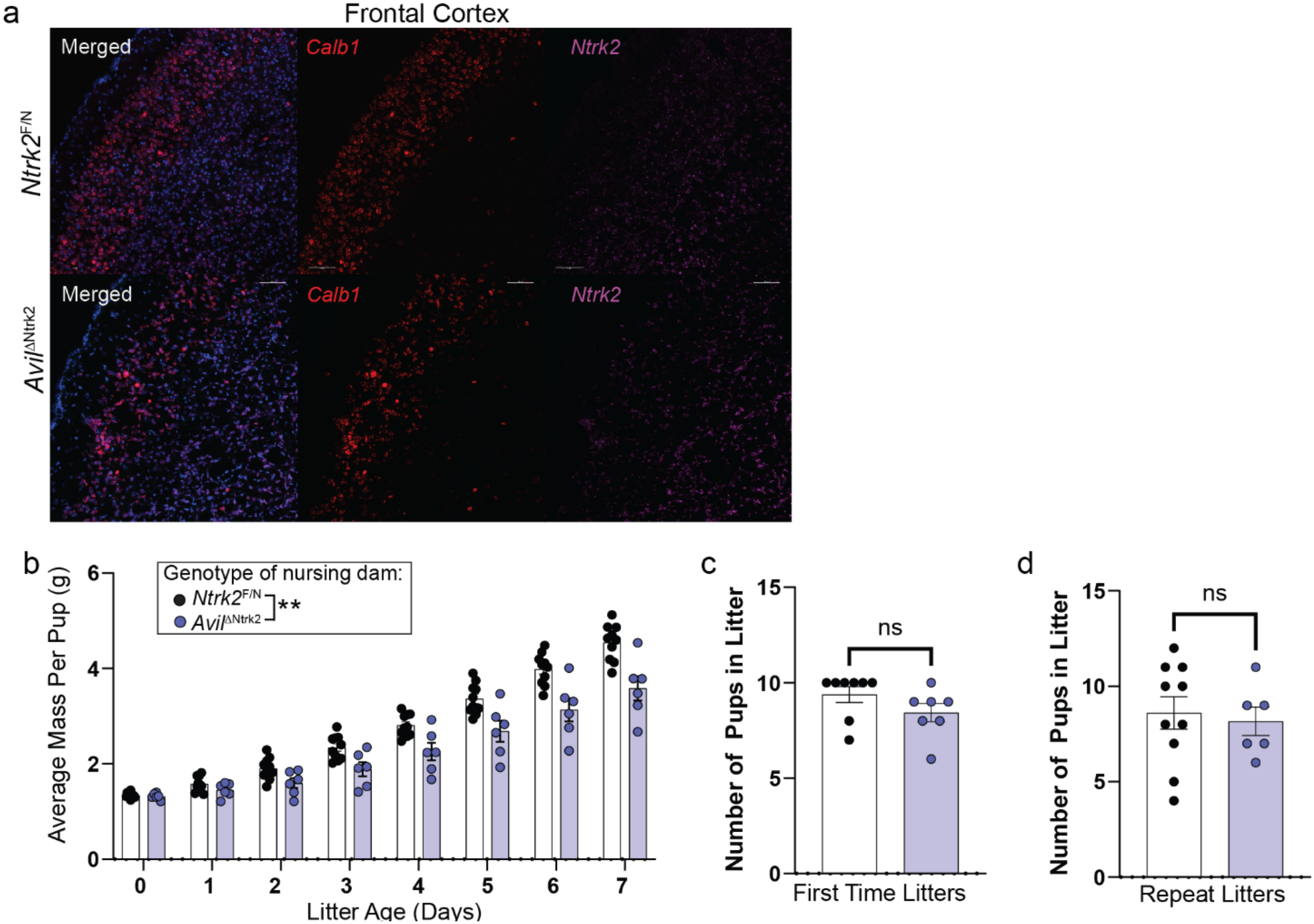
| *Ntrk2* expression in brain and additional lactation measures in *Avil*^ΔNtrk2^ mice. (*Related to* Fig. 3) **(a)** Fluorescence in situ hybridization in frontal cortex of lactating *Ntrk2*^F/N^ (top) and *Avil*^ΔNtrk2^ (bottom) mice. Merge with DAPI (gray, left), *Calb1* (red, center), *Ntrk2* (purple, right). *Ntrk2* expression is retained in the brain, confirming that deletion is restricted to the periphery. **(b)** Pup mass gain from birth to postnatal day 7 in second and third litters. **(c, d)** Litter size for the first litters shown in Fig. 3d **(c)** and for the repeat litters in panel b **(d)**. Images are maximum projections; scale bar, 100 μm. Data are mean ± SEM; each point is one dam. Statistics: two-way ANOVA **(b)**; unpaired Welch’s *t*-test (**c–d**); \*\**P* < 0.01.

**Extended Data Figure 5.**
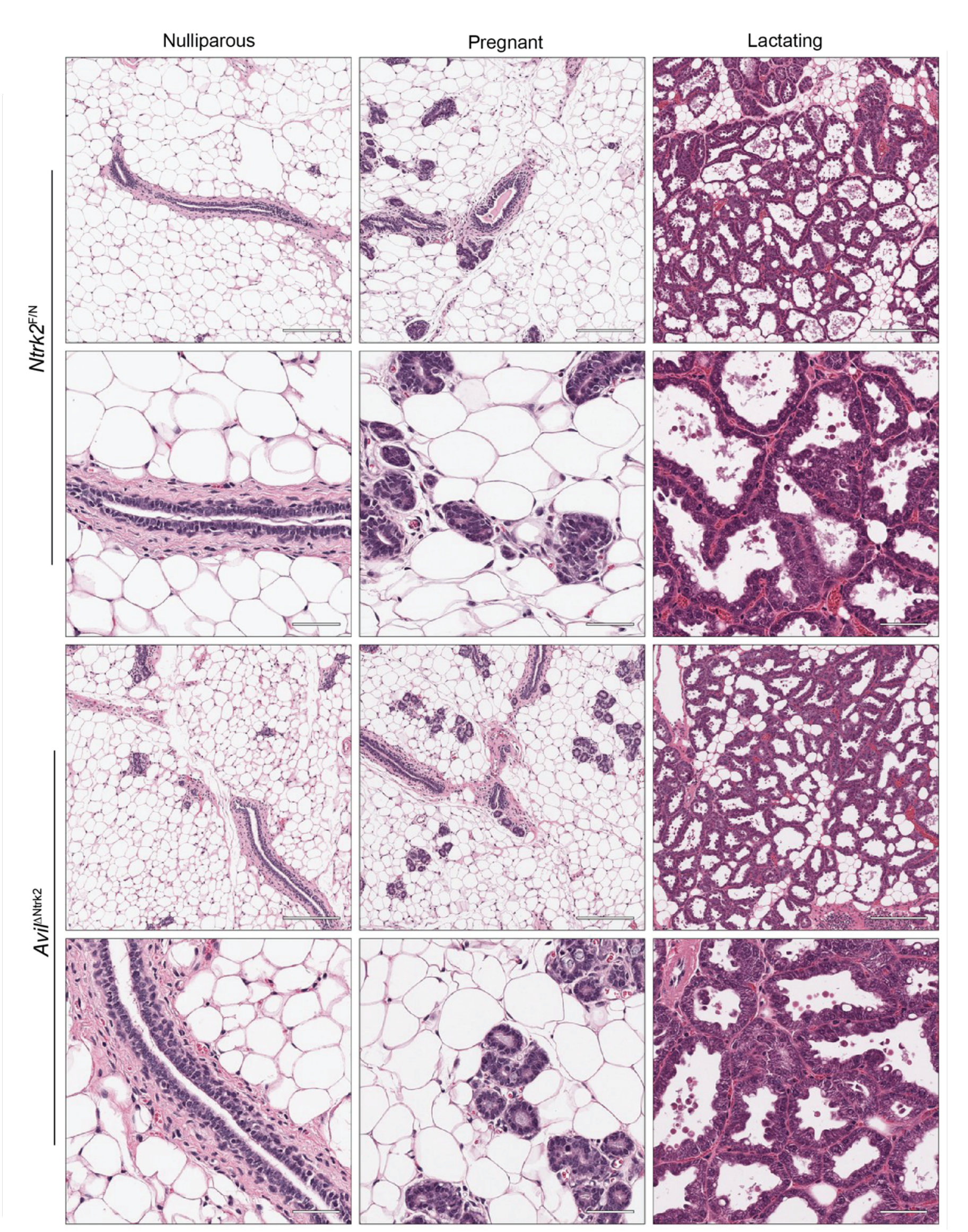
| Mammary gland histology is comparable between genotypes across physiological states. *(Related to* Fig. 4) Hematoxylin and eosin–stained mammary gland from *Ntrk2*^F/N^ (top rows) and *Avil*^ΔNtrk2^ (bottom rows) females in nulliparous (left), pregnant (center), and lactating (right) states. Low magnification (1 mm² field) above, high magnification (300 μm² field) below. Scale bars, 200 μm (low magnification) and 50 μm (high magnification). *n* = 2 glands per mouse, 3 mice per genotype per state.

**Extended Data Figure 6.**
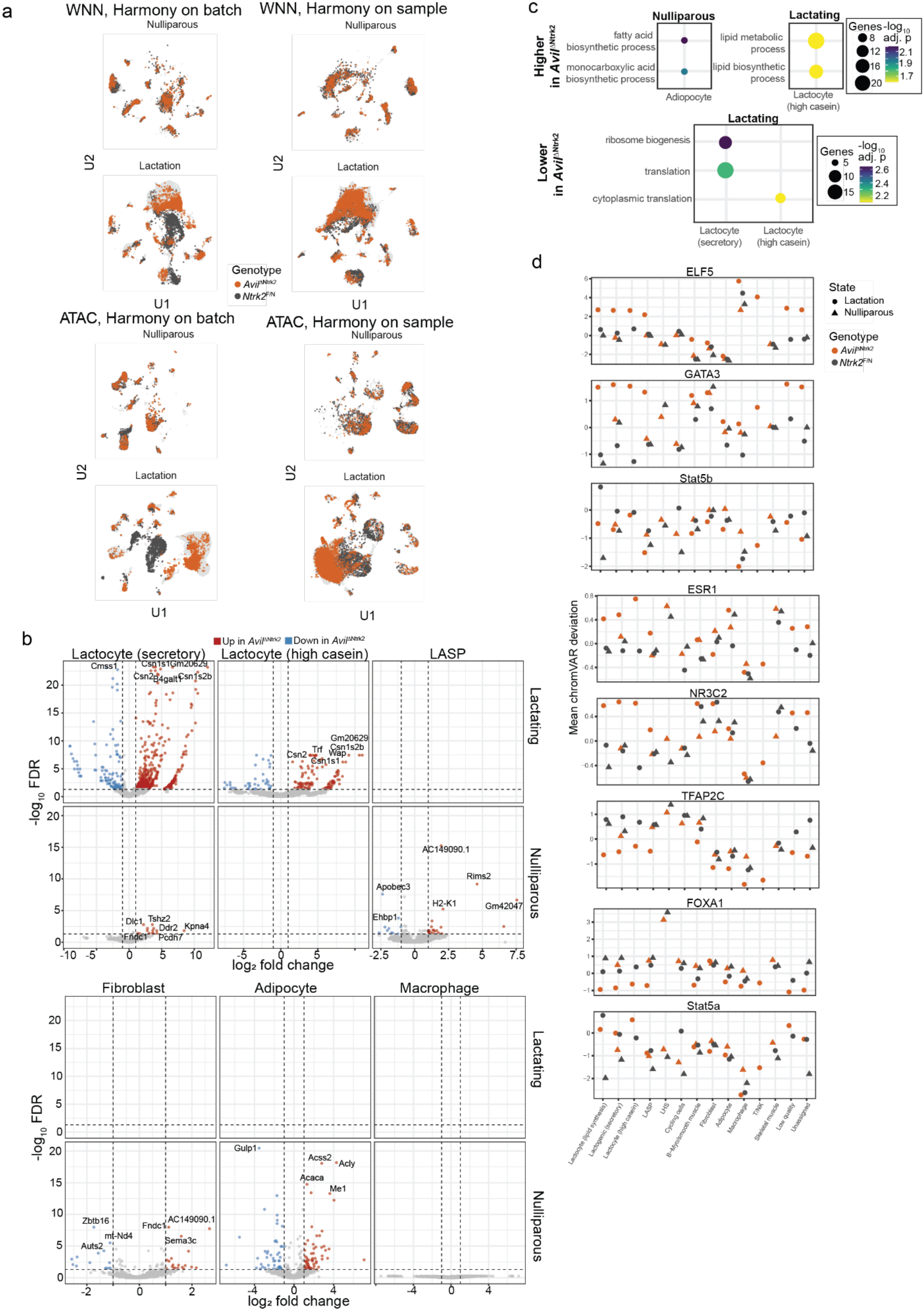
| Multiome quality control and differential analysis between genotypes. (*Related to* Fig. 4) **(a)** Weighted nearest neighbor integration and Harmony batch correction across genotypes and states. **(b)** Volcano plots of differentially expressed genes between *Ntrk2*^F/N^ and *Avil*^ΔNtrk2^ glands in nulliparous and lactating mice. **(c)** Gene ontology analysis of the differentially expressed genes quantified in Fig. 4b. **(d)** Transcription factor motif deviation from the mean across cell types, compared by state and genotype. *n* = 1 mouse per genotype per state. Significance thresholds for **(b)** are given in Methods.

**Extended Data Figure 7.**
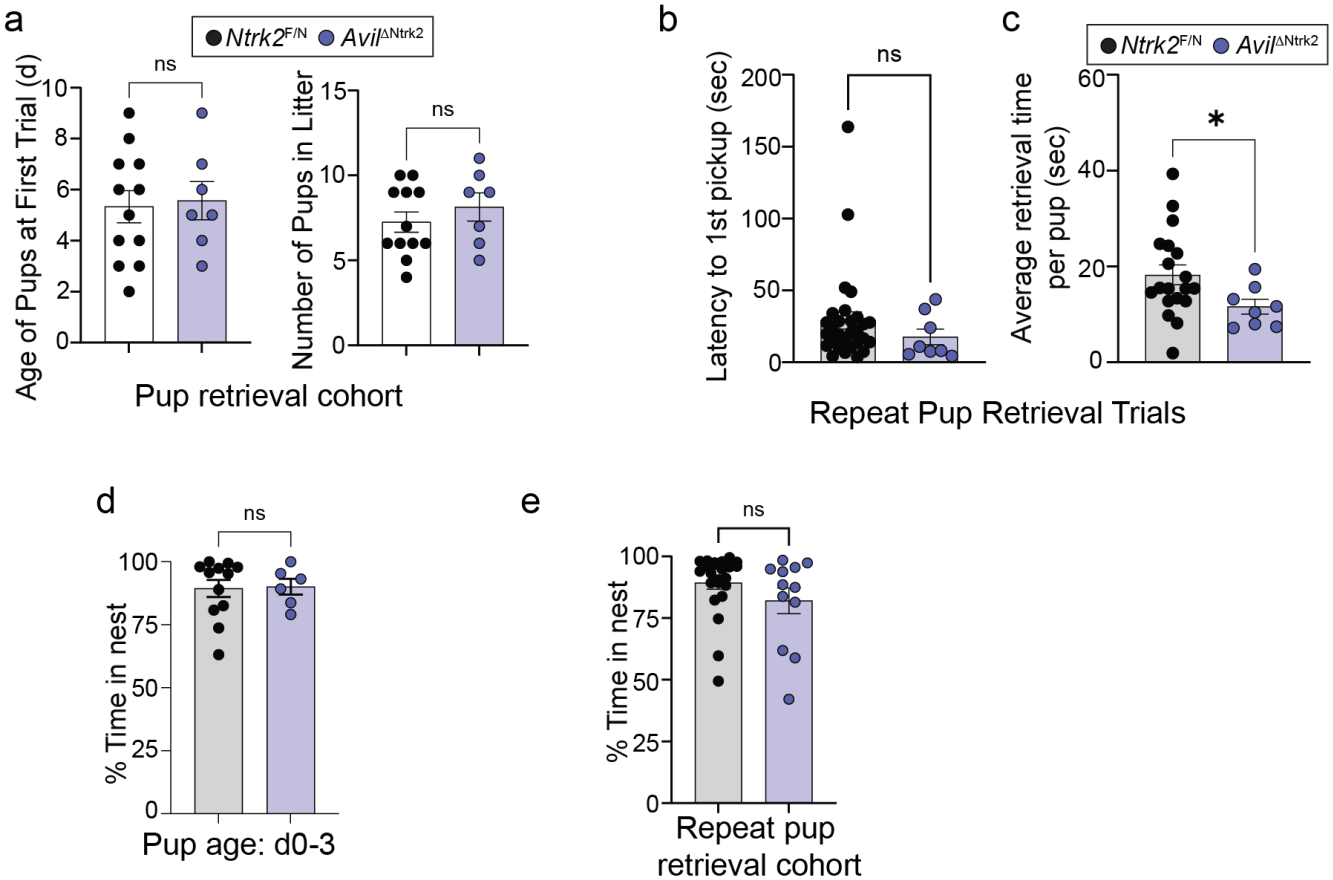
| Maternal behavior in *Avil*^ΔNtrk2^ dams across repeated trials. *(Related to* Fig. 5) **(a)** Pup age and litter size for the retrieval trial shown in Fig. 5a–c. **(b, c)** Latency to first pup pickup **(b)** and mean retrieval time per pup **(c)** in repeat retrieval trials with the same cohort, at pup ages 4–11 days. **(d, e)** Percent time on nest without preceding pup separation at postnatal days 0–3 **(d)**, and following repeat separation and retrieval trials at pup ages 4–14 days **(e)**. Data are mean ± SEM; each point is one dam (*n* = 13 *Ntrk2*^F/N^, 7 *Avil*^ΔNtrk2^). *Ntrk2*^F/N^, black; *Avil*^ΔNtrk2^, purple. Statistics: unpaired Welch’s *t*-test. \**P* < 0.05.

**Extended Data Figure 8.**
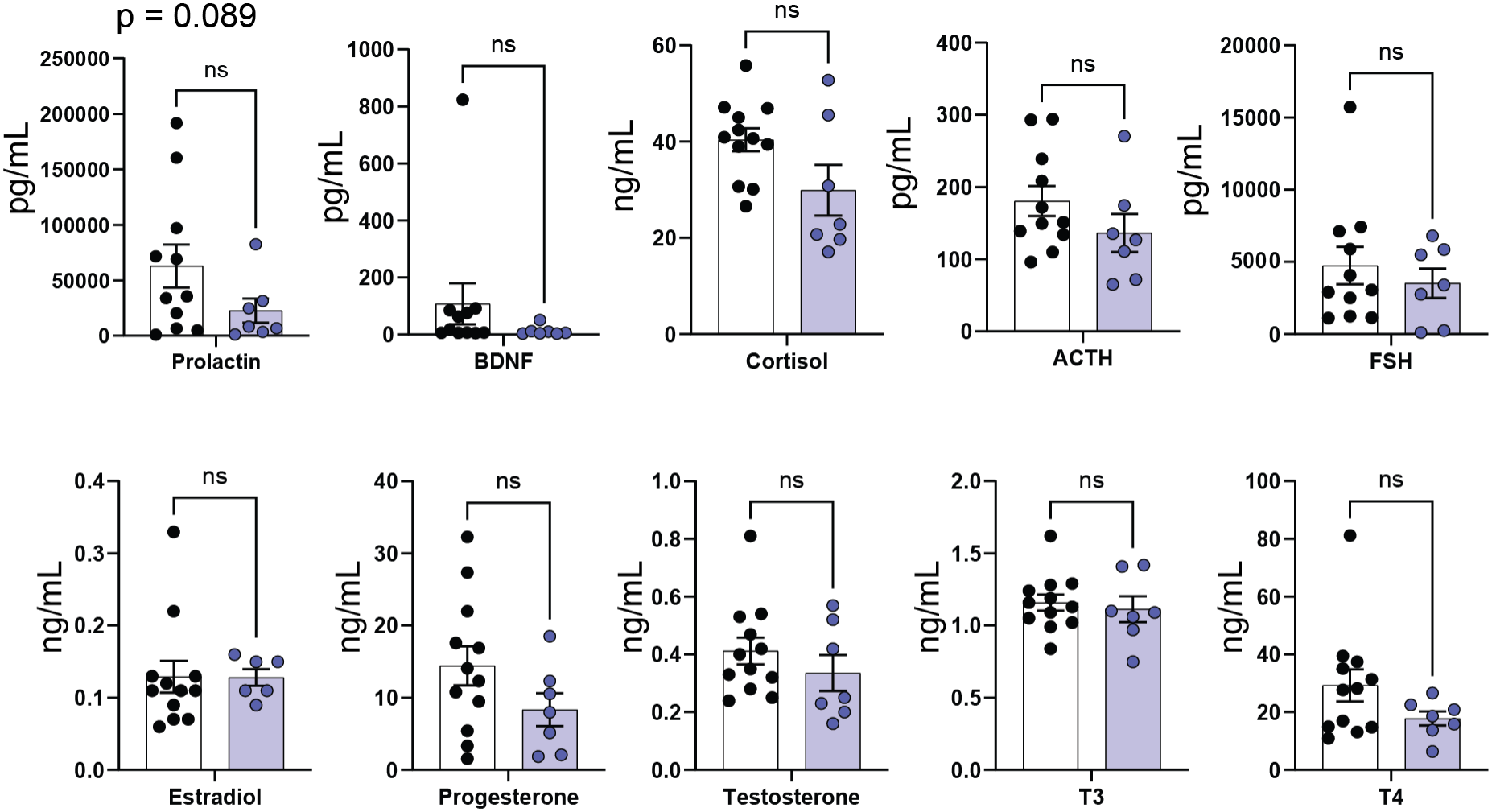
**| Circulating hormones other than oxytocin are largely unchanged in *Avil*^ΔNtrk2^ dams.***(Related to* Fig. 5) Plasma concentrations of prolactin, BDNF, cortisol, ACTH, FSH, estradiol, progesterone, testosterone, T3, and T4 in lactating *Ntrk2*^F/N^ (black) and *Avil*^ΔNtrk2^ (purple) mice, measured by multiplex bead-based assay. Data are mean ± SEM; each point is the mean of technical duplicates or triplicates for one mouse (*n* = 12 *Ntrk2*^F/N^, 7 *Avil*^ΔNtrk2^). Statistics: unpaired Welch’s *t*-test.

**Extended Data Figure 9.**
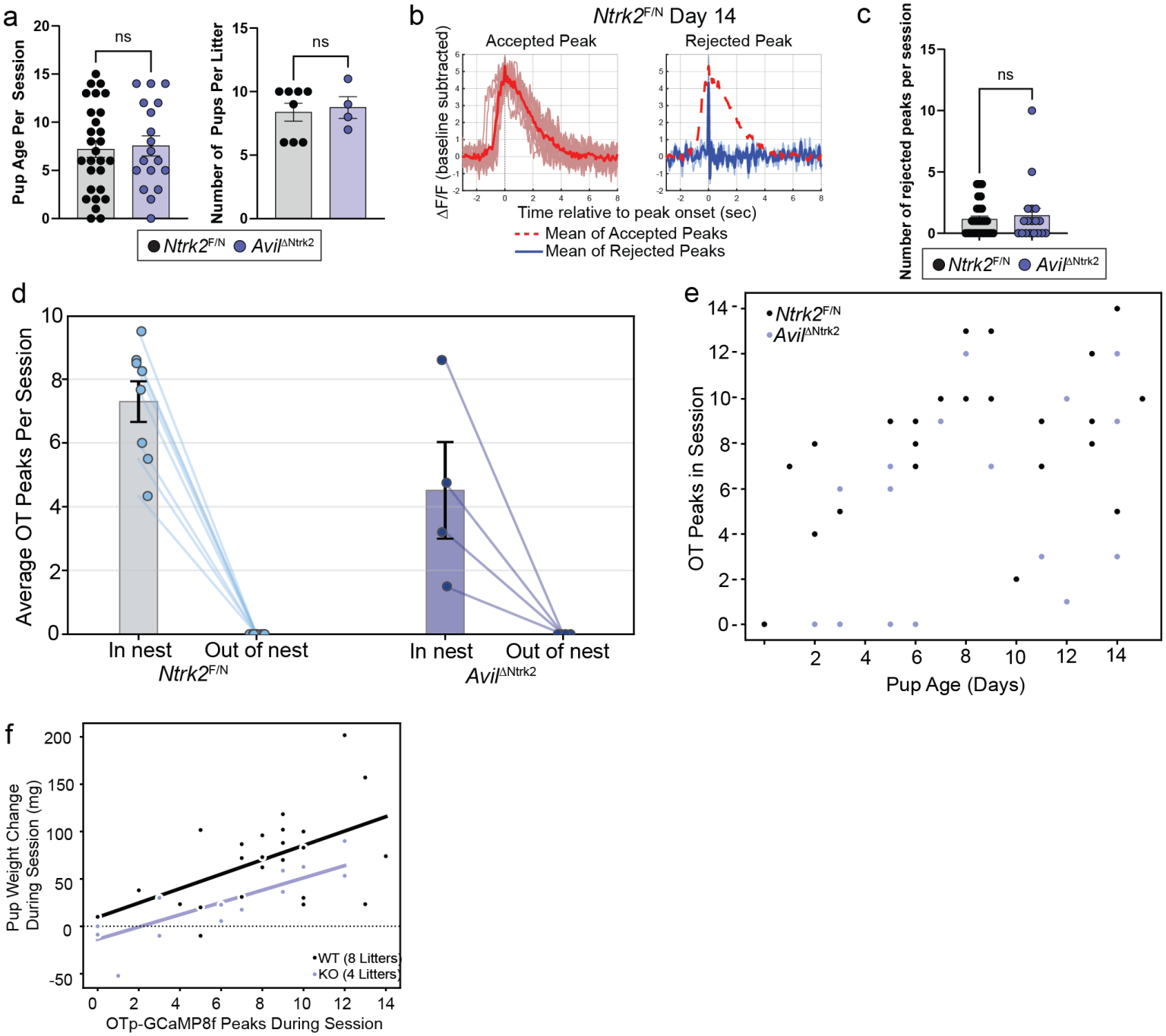
| Characterization of OT^PVH^ fiber photometry recordings during nursing. *(Related to* Fig. 5) **(a)** Pup age per session (left, each point one session) and litter size (right, each point one litter), across all recordings. **(b)** Representative waveforms of confirmed (left, red) and rejected (right, purple) peaks from a single session, related to Fig. 5g. **(c)** Number of rejected peaks per session across all sessions; each point is one session. **(d)** Peaks occurring while the dam was on versus off the nest, averaged across sessions per litter, for *Ntrk2*^F/N^ (left) and *Avil*^ΔNtrk2^ (right) mice. **(e)** Number of peaks per session as a function of pup age; each point is one session. **(f)** Relationship between peak number and pup mass change within a session. Data are mean ± SEM. *Ntrk2*^F/N^, black; *Avil*^ΔNtrk2^, purple. *n* = 27 sessions from 8 litters (5 *Ntrk2*^F/N^ mice) and 18 sessions from 4 litters (2 *Avil*^ΔNtrk2^ mice). Statistics: unpaired Welch’s *t*-test (**a, c**); **(e)** Spearman correlation (rho = 0.45, p = 0.0022), and **(f)** Within-litter repeated measures correlation (r = 0.75, p = 6.62e-07), slope did not differ between genotypes (p = 0.91).

**Extended Data Figure 10.**
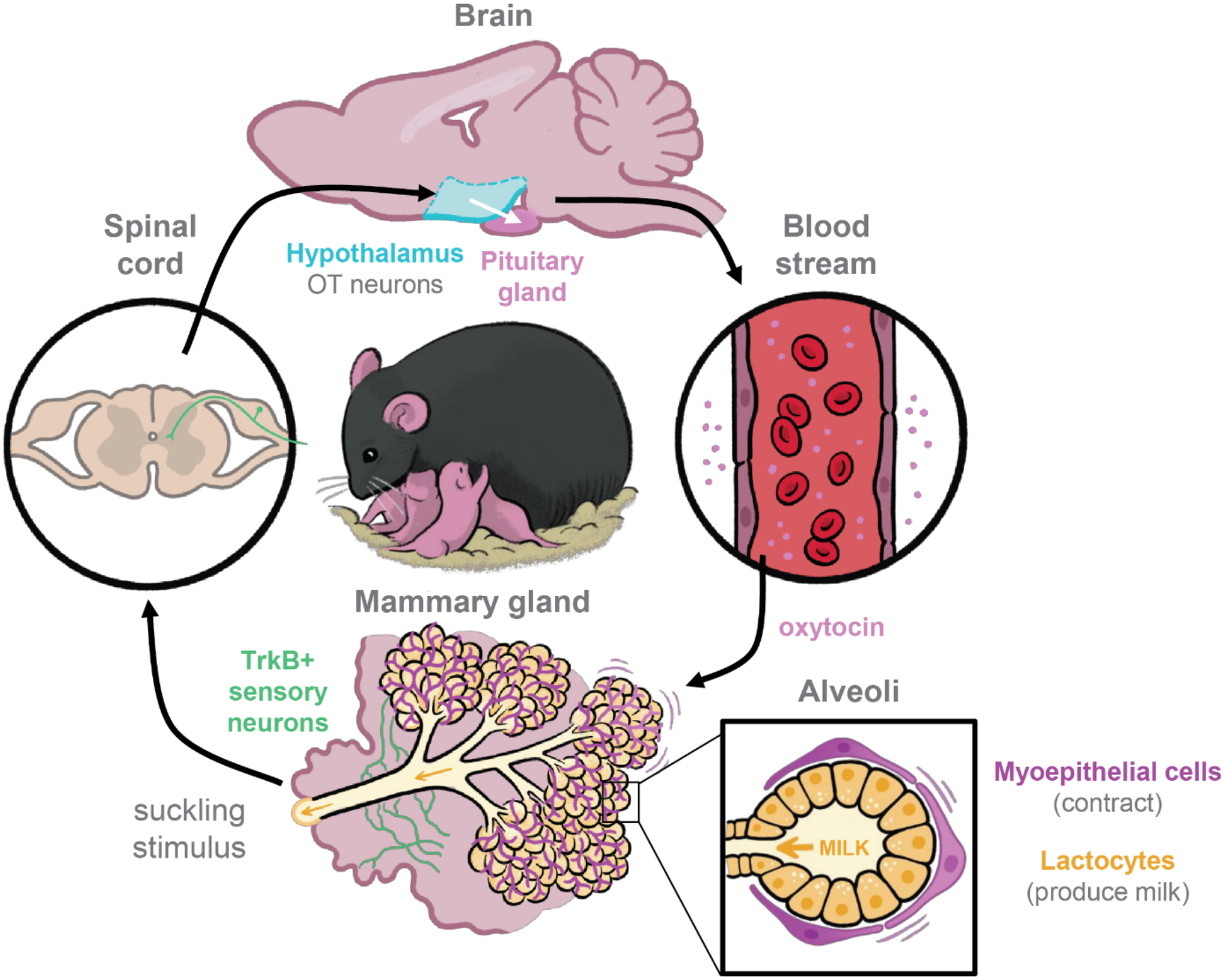
| Summary model. TrkB⁺ sensory neurons densely innervate the proximal lactiferous ducts and sparsely innervate the nipple. In *Avil*^ΔNtrk2^ dams, duct innervation and associated S100b⁺ glia are lost. These animals retain normal mammary gland development, milk production, myoepithelial contractility, and maternal behavior, but show milk accumulation within alveoli, reduced OT^PVH^ neuron activity during nursing, and lower circulating oxytocin, resulting in markedly impaired milk transfer to offspring. TrkB⁺ duct-innervating neurons therefore constitute an afferent arm of the milk ejection reflex.

## REFERENCES

1. Crowley, W. R. Neuroendocrine regulation of lactation and milk production. Compr. Physiol. 5, 255– 291 (2015).

2. Neville, M. CHAPTER 57 -Lactation and Its Hormonal Control. in Knobil and Neill’s Physiology of Reproduction (Third Edition) 2993–3054 (Academic Press, 2006). doi:10.1016/B978-012515400-0/50062-2.

3. Ott, I. & Scott, J. C. The action of infundibulin upon the mammary secretion. Proc. Soc. Exp. Biol. Med. 8, 48–49 (1910).

4. Lyons, K. E., Ryan, C. A., Dempsey, E. M., Ross, R. P. & Stanton, C. Breast Milk, a Source of Beneficial Microbes and Associated Benefits for Infant Health. Nutrients 12, 1039 (2020).

5. Andreas, N. J., Kampmann, B. & Mehring Le-Doare, K. Human breast milk: A review on its composition and bioactivity. Early Hum. Dev. 91, 629–635 (2015).

6. Bode, L., Raman, A. S., Murch, S. H., Rollins, N. C. & Gordon, J. I. Understanding the mother-breastmilk-infant ‘triad’. Science 367, 1070–1072 (2020).

7. Yukinaga, H. et al. Recording and manipulation of the maternal oxytocin neural activities in mice. Curr. Biol. 32, 3821–3829.e6 (2022).

8. Yaguchi, K. et al. Dynamic modulation of pulsatile activities of oxytocin neurons in lactating wild-type mice. PloS One 18, e0285589 (2023).

9. Marlin, B. J., Mitre, M., D’amour, J. A., Chao, M. V. & Froemke, R. C. Oxytocin enables maternal behaviour by balancing cortical inhibition. Nature 520, 499–504 (2015).

10. Armstrong, W. E. Central Nervous System Control of Oxytocin Secretion during Lactation. in Knobil and Neill’s Physiology of Reproduction 527–563 (Elsevier, 2015). doi:10.1016/B978-0-12-397175-3.00013-2.

11. Cross, B. A. & Harris, G. W. Milk ejection following electrical stimulation of the pituitary stalk in rabbits. Nature 166, 994–995 (1950).

12. McNeilly, A. S., Robinson, I. C., Houston, M. J. & Howie, P. W. Release of oxytocin and prolactin in response to suckling. Br. Med. J. 286, 257–259 (1983).

13. Clarkson, J. et al. A prolactin-receptive neural circuit drives maternal interactions with pups in mice. Sci. Adv. 12, eady6498 (2026).

14. Eriksson, M., Lindh, B., Uvnäs-Moberg, K. & Hökfelt, T. Distribution and origin of peptide-containing nerve fibres in the rat and human mammary gland. Neuroscience 70, 227–245 (1996).

15. Montagna, W. & Macpherson, E. E. Proceedings: Some neglected aspects of the anatomy of human breasts. J. Invest. Dermatol. 63, 10–16 (1974).

16. Thulesen, J., Rasmussen, T. N., Schmidt, P., Holst, J. J. & Poulsen, S. S. Calcitonin gene-related peptide (CGRP) in the nipple of the rat mammary gland. Histochemistry 102, 437–444 (1994).

17. Abraira, V. E. & Ginty, D. D. The sensory neurons of touch. Neuron 79, 618–639 (2013).

18. Handler, A. & Ginty, D. D. The mechanosensory neurons of touch and their mechanisms of activation. Nat. Rev. Neurosci. 22, 521–537 (2021).

19. Zimmerman, A., Bai, L. & Ginty, D. D. The gentle touch receptors of mammalian skin. Science 346, 950–954 (2014).

20. Mayerl, C. J. & German, R. Z. Evolution, diversification and function of the maternal–infant dyad in mammalian feeding. Philos. Trans. R. Soc. B Biol. Sci. 378, 20220554.

21. Bach, K. et al. Differentiation dynamics of mammary epithelial cells revealed by single-cell RNA sequencing. Nat. Commun. 8, 2128 (2017).

22. Gray, G. K. et al. Defining breast epithelial cell types in the single-cell era. Dev. Cell 60, 2218–2236 (2025).

23. Reed, A. D. et al. A single-cell atlas enables mapping of homeostatic cellular shifts in the adult human breast. Nat. Genet. 56, 652–662 (2024).

24. Pal, B. et al. Single cell transcriptome atlas of mouse mammary epithelial cells across development. Breast Cancer Res. BCR 23, 69 (2021).

25. Pal, B. et al. Construction of developmental lineage relationships in the mouse mammary gland by single-cell RNA profiling. Nat. Commun. 8, 1627 (2017).

26. Furlan, A. et al. Visceral motor neuron diversity delineates a cellular basis for nipple-and pilo-erection muscle control. Nat. Neurosci. 19, 1331–1340 (2016).

27. Ye, Z., Xu, Y., Zhang, M. & Cai, C. Sympathetic nerve signals: orchestrators of mammary development and stem cell vitality. J. Mol. Cell Biol. 16, mjae020 (2024).

28. Maity, S. et al. A sex hormone-BDNF-TrkB axis directs sympathetic innervation in the mammary gland. Sci. Rep. 16, 32223 (2026).

29. Tasker, J. G., Theodosis, D. T. & Poulain, D. A. Afferent projections from the mammary glands to the spinal cord in the lactating rat--I. A neuroanatomical study using the transganglionic transport of horseradish peroxidase-wheatgerm agglutinin. Neuroscience 19, 495–509 (1986).

30. Qi, L. et al. A mouse DRG genetic toolkit reveals morphological and physiological diversity of somatosensory neuron subtypes. Cell 187, 1508–1526.e16 (2024).

31. Lezgiyeva, K. et al. Fast-conducting mechanonociceptors uniquely engage reflexive and affective pain circuitry to drive protective responses. Neuron 114, 4058–4075.e11 (2026).

32. Villarino, N. W. et al. Labeling PIEZO2 activity in the peripheral nervous system. Neuron 111, 2488–2501.e8 (2023).

33. Liu, Y. et al. Sexually dimorphic BDNF signaling directs sensory innervation of the mammary gland. Science 338, 1357–1360 (2012).

34. Dhandapani, R. et al. Control of mechanical pain hypersensitivity in mice through ligand-targeted photoablation of TrkB-positive sensory neurons. Nat. Commun. 9, 1640 (2018).

35. Qi, L. et al. Krause corpuscles are genital vibrotactile sensors for sexual behaviours. Nature 630, 926– 934 (2024).

36. Neubarth, N. L. et al. Meissner corpuscles and their spatially intermingled afferents underlie gentle touch perception. Science 368, eabb2751 (2020).

37. Dawson, C. A. et al. Tissue-resident ductal macrophages survey the mammary epithelium and facilitate tissue remodelling. Nat. Cell Biol. 22, 546–558 (2020).

38. Corral, D. et al. Mammary intraepithelial lymphocytes promote lactogenesis and offspring fitness. Cell 188, 1662–1680.e24 (2025).

39. Cansever, D. et al. Lactation-associated macrophages exist in murine mammary tissue and human milk. Nat. Immunol. 24, 1098–1109 (2023).

40. Jaquish, A. et al. Mammary intraepithelial lymphocytes and intestinal inputs shape T cell dynamics in lactogenesis. Nat. Immunol. 26, 1411–1422 (2025).

41. Valtcheva, S. et al. Neural circuitry for maternal oxytocin release induced by infant cries. Nature 621, 788–795 (2023).

42. Froemke, R. C. & Young, L. J. Oxytocin, Neural Plasticity, and Social Behavior. Annu. Rev. Neurosci. 44, 359–381 (2021).

43. Yukinaga, H. & Miyamichi, K. Oxytocin and neuroscience of lactation: Insights from the molecular genetic approach. Neurosci. Res. 216, 104873 (2025).

44. Cleverley, J. D. & Folley, S. J. The blood levels of oxytocin during machine milking in cows with some observations on its half-life in the circulation. J. Endocrinol. 46, 347–361 (1970).

45. Folley, S. J. & Knaggs, G. S. Milk-ejection activity (oxytocin) in the external jugular vein blood of the cow, goat and sow, in relation to the stimulus of milking or suckling. J. Endocrinol. 34, 197–214 (1966).

46. Wakerley, J. B. & Lincoln, D. W. The milk-ejection reflex of the rat: a 20- to 40-fold acceleration in the firing of paraventricular neurones during oxytocin release. J. Endocrinol. 57, 477–493 (1973).

47. Yaguchi, K., Miyamichi, K. & Tasaka, G.-I. Flexible adjustment of oxytocin neuron activity in mouse dams revealed by microendoscopy. Sci. Adv. 10, eadt1555 (2024).

48. Moret-Tatay, A., Pérez-Bermejo, M., Asins-Cubells, A., Moret-Tatay, C. & Murillo-Llorente, M. T. A Systematic Review of Multifactorial Barriers Related to Breastfeeding. Healthcare 13, 1225 (2025).

49. Gautam, M. et al. Distinct local and global functions of mouse Aβ low-threshold mechanoreceptors in mechanical nociception. Nat. Commun. 15, 2911 (2024).

50. Elias, L. J. et al. Touch neurons underlying dopaminergic pleasurable touch and sexual receptivity. Cell 186, 577–590.e16 (2023).

51. Vrontou, S., Wong, A. M., Rau, K. K., Koerber, H. R. & Anderson, D. J. Genetic identification of C fibres that detect massage-like stroking of hairy skin in vivo. Nature 493, 669–673 (2013).

52. Zhang, D. et al. C-LTMRs evoke wet dog shakes via the spinoparabrachial pathway. Science 386, 686– 692 (2024).

53. Swain, J. E. et al. Approaching the biology of human parental attachment: brain imaging, oxytocin and coordinated assessments of mothers and fathers. Brain Res. 1580, 78–101 (2014).

54. Wilson, E., Woodd, S. L. & Benova, L. Incidence of and Risk Factors for Lactational Mastitis: A Systematic Review. J. Hum. Lact. Off. J. Int. Lact. Consult. Assoc. 36, 673–686 (2020).

55. Schwartz, K. et al. Factors associated with weaning in the first 3 months postpartum. J. Fam. Pract. 51, 439–444 (2002).

56. Niu, C. et al. Genetic Dissection of BDNF and TrkB Expression in Glial Cells. Biomolecules 14, 91 (2024).

57. Bakdash, J. Z. & Marusich, L. R. Repeated Measures Correlation. Front. Psychol. 8, (2017).

58. Davis, F. M. et al. Essential role of Orai1 store-operated calcium channels in lactation. Proc. Natl. Acad. Sci. 112, 5827–5832 (2015).

